# Theta burst stimulation of the left dorsolateral prefrontal cortex reduces cortical reactivity irrespective of protocol

**DOI:** 10.64898/2026.12.01.770464

**Authors:** Anna-Lisa Schuler, Gian Marco Duma, Ravjot Rehsi, Gurwinder Johal, Giovanni Pellegrino

**Author notes:** Corresponding author: Giovanni Pellegrino, MD, PhD, Department of Clinical Neurological Sciences, Schulich School of Medicine & Dentistry, Western University, 339 Windermere Road, London, Ontario N6A 5A5, Canada.

## Abstract

**Background:** Theta burst stimulation (TBS) modulates cortical excitability, yet its physiological effects outside the motor cortex remain unclear.

**Objective:** We examined whether broad TMS-evoked EEG response amplitudes capture neuromodulatory effects in the left dorsolateral prefrontal cortex (DLPFC) and whether resting-state EEG tracks these responses.

**Methods:** We reanalyzed a public, sham-controlled crossover dataset comprising 24 healthy adults and 118 sessions of continuous TBS (cTBS), intermittent TBS (iTBS), or sham stimulation. TMS-EEG and resting-state EEG were recorded before and three times after stimulation. Broad response amplitudes and conventional TMS-evoked potential components were analyzed with baseline-adjusted mixed-effects models. The main outcome was all-channel root mean square (RMS) amplitude 60–300 ms post-pulse. Sham-adjusted changes in seven source-space resting-state measures were correlated with RMS changes.

**Results:** Both cTBS and iTBS reduced pooled RMS amplitude relative to sham (cTBS: β = −0.410 µV, q < 0.001; iTBS: β = −0.332 µV, q < 0.001), without differing from each other. Conventional components showed no corrected effects. Resting-state gamma-band spatial phase synchrony changes correlated positively with RMS changes (mean Spearman’s ρ = 0.504, q = 0.010; cTBS ρ = 0.538; iTBS ρ = 0.470). No resting-state measure showed a corrected active-versus-sham effect in the left DLPFC.

**Conclusions:** Broad TMS-evoked response amplitude revealed clear, sham-controlled effects of prefrontal TBS that conventional components missed; similar effects of both protocols do not support the inhibitory-cTBS/excitatory-iTBS distinction. Resting-state gamma synchrony tracked individual TMS-EEG response changes without detecting group-level effects, supporting its use as a marker of cortical responsiveness.

**Highlights:**

• Both cTBS and iTBS reduced global TMS-evoked EEG responses relative to sham
• Simple global response amplitude revealed TBS effects missed by single TEP peaks
• Similar cTBS and iTBS effects challenge the inhibitory–excitatory TBS dichotomy
• Resting-state gamma synchrony tracked individual changes in TMS-evoked responses

## 1. Introduction

Theta burst stimulation (TBS) — the nested application of 50 Hz bursts of transcranial magnetic stimulation (TMS) delivered at a repetition frequency of 5 Hz — has become an invaluable protocol for inducing cortical plasticity in health and disease [1–3].

Early studies on primary motor cortex (M1) suggested that intermittent theta burst stimulation (iTBS) induces a focal increase in cortical excitability and long-term potentiation (LTP)-like plasticity, whereas continuous theta burst stimulation (cTBS) induces a focal decrease in excitability and long-term depression (LTD)-like plasticity [1–3]. The validity of these effects is widely assumed for the planning and implementation of TBS studies and clinical applications in different cortical areas [4,5].

However, even TBS effects over M1 turned out to be highly variable [6–9] and – more importantly – the distinction between inhibitory cTBS and excitatory iTBS has overall been challenged recently [10,11]. While changes in excitability can be quantified and validated from single-pulse TMS motor evoked potentials (MEPs) recorded before and after TBS in M1, quantification of TBS effects for cortical areas outside M1 requires combined multimodal imaging and brain stimulation, for instance with simultaneous TMS-EEG [12,13]. For non-motor targets, the key question is therefore how the cortex actually responds to TBS, rather than whether a protocol is conventionally labelled inhibitory or excitatory [10,11]. Since most therapeutic applications of TBS target association cortices outside M1, efficient approaches for individual characterization of cortical responsiveness to TMS are crucially needed. A prominent application is iTBS to the left dorsolateral prefrontal cortex (DLPFC) in patients with treatment-resistant depression [14], and prefrontal TBS is increasingly being explored in other conditions such as obsessive-compulsive disorder [15].

Recently, there has been an attempt to move away from complex simultaneous recordings by leveraging intrinsic measures of cortical excitability that can be extracted from resting state brain activity, without the need of simultaneous stimulation. Although promising to characterize cortical excitability patterns outside M1, the reliability of these approaches has only been partially validated, and their interpretation is to be taken with caution [1,16–26].

We have recently reported a relationship between one specific intrinsic measure (gamma synchrony; Meisel et al. [16]) and TMS-based M1 excitability [18]. The same characterization for the effects of iTBS and cTBS in the DLPFC as a prominent hub for TMS treatments remains to be uncovered. Establishing this relationship in the DLPFC first requires identifying a TMS-EEG measure that captures the response to TBS.

Specifically, simultaneous TMS-EEG allows direct recording of the brain’s electrical response to single TMS pulses: TMS perturbs the cortex while EEG measures the cortical response to that perturbation. This preserves the input–output logic used in M1 but reads the output from brain activity rather than from muscle activity [1,27]. Excitability has typically been inferred from the amplitude of TMS-evoked potentials (TEPs) at specific latencies, considering peaks such as the N40, P60, N100, and P200 [28,29]. The amplitude of individual peaks may reflect not only the level of excitability but also the function of the underlying pathways, such as GABAergic or glutamatergic transmission [28,29]. However, these responses are strongly influenced by stimulation intensity, coil position and orientation, sensory co-stimulation, artifacts, preprocessing pipeline, and brain state [27,30–32]. From a simpler perspective, excitability can be viewed as the overall magnitude of the cortical response to a stimulus [1], so that a global response measure may be easier to obtain and more robust. This view aligns with early TMS-EEG studies of cortical reactivity [33,34] and with recent work quantifying excitability from the magnitude of the general response to invasive electrical stimulation in patients with epilepsy, where only the amplitude of the overall response is considered [35–38]. Recent TMS-EEG/MRS work further suggests that DLPFC responses have weaker and more complex links to local neurometabolites than sensorimotor responses, with useful information sometimes emerging more clearly at the global-field level [39]. For the DLPFC specifically, it remains unclear whether — and which — TMS-EEG responses capture TBS effects [40–42]. In the dataset analysed here, conventional TEP components and TMS-related oscillations showed no significant TBS effects relative to sham [42], and TBS-induced TEP changes were poorly reproducible [41].

Here, we analyzed resting-state and TMS-EEG data recorded before and after iTBS, cTBS, and sham stimulation of the left DLPFC to test whether broad TMS-evoked response-amplitude measures capture DLPFC changes after TBS better than conventional single-peak measures. We also tested whether cTBS and iTBS produce the opposite effects predicted from M1. Moreover, we were interested if this TMS-based measure relates to a purely EEG-based measure, where we have recently shown a relationship in M1. Validating this approach in the frontal cortex has the potential to better characterize the effects of TBS for the treatment of neuropsychiatric conditions in the future.

## 2. Materials and methods

### 2.1. Dataset and participants

We analyzed the public DLPFC theta burst stimulation dataset reported by Moffa and colleagues [40,43]. All details regarding experimental design and data acquisition can be found in that publication. The source study included 24 healthy adults (11 females; mean age 25.2 +/-9.9 years; min/max 18-65 years). All participants were right-handed. In a single-blind crossover design, each participant was scheduled for two iTBS, two cTBS and one sham session, in pseudo-randomized order and at least one week apart (Supplementary Methods M1). Within each session, single-pulse TMS-EEG was recorded before theta burst stimulation and at 2, 15, and 30 minutes after stimulation (Figure 1).

**Figure 1.**
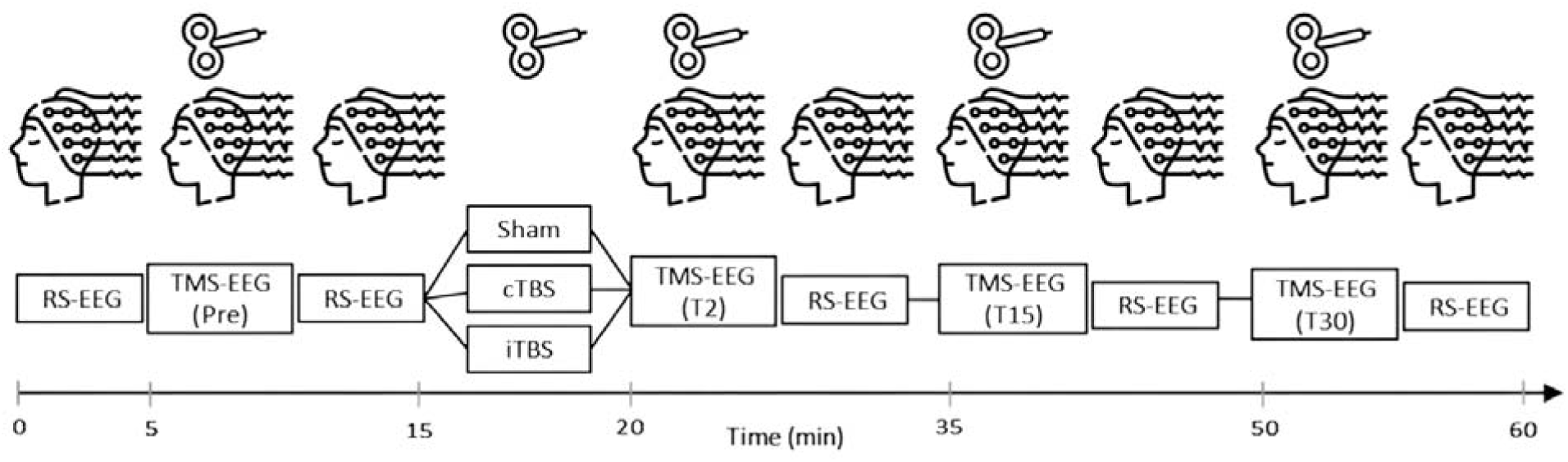
Experimental Time Course. Participants underwent two baseline RS-EEG runs and one TMS-EEG recording prior to stimulation. After stimulation they underwent TMS-EEG recordings 2, 15 and 30 minutes after stimulation ended, always followed by a RS-EEG recording. Reproduced and modified from Moffa et al. (2022) [40] under a Creative Commons CC BY 4.0 licence. T2 = 2 minutes after stimulation; T15 = 15 minutes after stimulation; T30 = 30 minutes after stimulation.

Each TMS-EEG block included 100 single TMS pulses delivered every 4 seconds with 10% jitter. Eyes-open resting-state EEG was recorded for four minutes at the start of the session and after each TMS-EEG block. This design was central to the present analysis because resting-state EEG and TMS-EEG could be compared within the same participants, sessions, stimulation conditions, and time points [40]. For this work, after data cleaning, we identified 472 eligible recordings from 24 participants and 118 stimulation sessions, corresponding to 48 iTBS sessions, 46 cTBS sessions (sub-15 and sub-21 had one available cTBS session each), and 24 sham sessions.

### 2.2. Data acquisition and stimulation protocol

EEG and TMS acquisition have been described in the source dataset paper [40]. EEG was recorded with a 2048 Hz sampling rate and a 64-channel 10-20 TMS-compatible cap. Additional channels recorded vertical and horizontal electrooculography, electrocardiography, and TMS trigger events. Theta burst stimulation and single-pulse TMS were delivered with a MagPro X100 stimulator and a 65-mm Cool-B65 figure-of-eight coil [40]. The coil was positioned tangentially over F3 to target the left DLPFC and was oriented 45 degrees relative to the parasagittal plane. Resting motor threshold was measured from the right first dorsal interosseous muscle. Single-pulse TMS was delivered at 120% of resting motor threshold. Theta burst stimulation was delivered at 75% of resting motor threshold.

The iTBS protocol consisted of 2-second trains repeated every 10 seconds for 192 seconds, for a total of 600 pulses. The cTBS protocol consisted of 600 pulses delivered continuously over 40 seconds. The sham condition used an inactive coil over the head and a second coil facing away from the participant to provide auditory stimulation and improve blinding. Sham stimulation protocol was balanced between participants (50% iTBS/ 50% cTBS). Participants also received white noise through earphones and wore earmuffs during TMS-EEG blocks.

### 2.3. TMS-EEG preprocessing and response measures

TMS-EEG preprocessing was performed in MATLAB using EEGLAB [44]. TMS pulse artifacts were removed from -5 to 15 ms around each TMS event and replaced by linear interpolation. Data were resampled to 256 Hz. Line noise was attenuated at 50 Hz with the Zapline-plus toolbox for EEGLAB [45]. Data were then high-pass filtered at 1 Hz. Artifact removal was performed automatically using GEDAI [46]. Residual artifacts were reduced using extended infomax independent component analysis, and component classification and rejection with ICLabel [47]. Preprocessing parameters are given in Supplementary Methods M1.

For TMS-EEG averaging, cleaned continuous datasets were epoched from -1000 to 1000 ms around TMS events and baseline corrected using the -500 to -50 ms pre-pulse interval. Each recording was averaged across its 100 TMS epochs. TMS-EEG analysis was kept in scalp-channel space. This avoided imposing a source model on the perturbational response and kept the analysis close to previous work on the same DLPFC dataset [41,42].

Two families of measures were extracted.

The first family consisted of broad response-amplitude measures. These were central to the present study because they match the operational definition of excitability as response magnitude to a defined perturbation [1]. We quantified global mean field power (GMFP), root mean square amplitude (RMS), and line length. EEG GMFP was summarized as mean GMFP, peak GMFP, area under the GMFP curve, and GMFP energy. RMS was defined as the square root of the mean squared voltage across channels and samples in the analysis window. Line length was defined for each channel as the sum of absolute successive voltage differences divided by the window duration, then averaged across channels. These metrics reduce dependence on component polarity and exact peak latency, and related evoked-potential work has used global field strength, RMS, and line length to quantify stimulation-evoked response magnitude [30,33,35,36].

The second family consisted of conventional TMS-evoked potential amplitudes. N40, P60, N100, and P200 amplitudes were extracted using fixed windows of 35-45 ms, 55-65 ms, 90-110 ms, and 180-220 ms, respectively. These components were included for comparability with earlier DLPFC TMS-EEG analyses [33,34,40–42]. Note that early peaks are more exposed to residual artifact and sensory co-stimulation, whereas later peaks can include recurrent network and sensory-evoked activity [1,30,31,41,42].

For broad response measures, two time windows were used. The 60-300 ms window was the main window for the present report. The 60-300 ms window reduces contamination from early residual TMS and muscle artifacts, but can still include auditory and somatosensory-evoked activity [1,30,31]. The 15-300 ms window was retained as a broader post-artifact sensitivity window and is reported in the supplementary material (Supplementary Section S1). We did not extend response windows beyond 300 ms because later periods are increasingly likely to include cognitive, and state-dependent activity rather than a direct perturbational response [1,30].

Amplitude metrics were exported for all EEG channels and for a left DLPFC channel ROI defined as F3, FC3, F1, and FC1. GMFP was exported for all analysis channels only, because it is a global spatial dispersion measure. For each post-stimulation recording, change metrics were computed relative to the matching pre-stimulation TMS-EEG block from the same participant, session, condition, metric, target, and time window.

### 2.4. Resting-state EEG preprocessing

Resting-state EEG preprocessing was performed in MATLAB using EEGLAB [44]. Recordings were resampled to 256 Hz. Line noise was attenuated using Zapline-plus for EEGLAB [45]. Data were high-pass filtered at 1 Hz. Residual artifacts were reduced using GEDAI [46], followed by ICA, and ICLabel [47].

Resting-state EEG analysis was performed in source space with Brainstorm [48]. This followed the same general approach used in our previous stimulation-neurophysiology, EEG-iTBS, and whole-cortex excitability work [18,19,49,50]. For source imaging, individual cortical surfaces were extracted from T1-weighted anatomical MRI using CAT12 [51], as in our previous work [18,19,49]. The forward model was computed in Brainstorm using the overlapping-spheres/multiple-shell model [48]. The inverse solution was computed with dynamic statistical parametric mapping (dSPM) [52–56].

Source-space values were summarized with Brainstorm scouts from the Schaefer_100_17net atlas, corresponding to the 100-parcel Schaefer cortical parcellation organized according to the Yeo 17-network solution [57]. For regional DLPFC summaries, we averaged the left lateral control-network parcels ContA_PFCl_1 L and ContA_PFCl_2 L, corresponding to CBIG Schaefer parcels 32 and 33.

Seven resting-state source-space measures were analyzed: gamma-band excitability (gamma synchrony), spectral exponent, spectral offset, sample entropy, DFA, DFA-based E/I, and relative alpha power. These measures were selected because they correspond to the main families of resting-state excitability proxies used in our previous EEG-iTBS and whole-cortex work [18–20].

Gamma-band excitability (gamma synchrony) corresponds to mean spatial phase synchronization over 65-90 Hz and has been linked to perturbational excitability estimates [18,49] and to pharmacological modulation of cortical excitability [16,21]; gamma synchrony has also been related to clinical status after stroke [58]. Spectral exponent and offset were extracted from the aperiodic 1/f component using spectral parameterization over 1-40 Hz [17,19,22,59,60]. A flatter spectrum is commonly interpreted as relatively greater excitation, whereas a steeper spectrum is commonly interpreted as relatively greater inhibition [17,22].

Sample entropy was included as a measure of temporal irregularity and signal complexity [19,24,61–63]. DFA and DFA-based E/I were included because long-range temporal correlations in neural activity are sensitive to excitation-inhibition balance [19,25,64]. Relative alpha power was included because alpha-band activity has been linked to cortical inhibition and excitation-inhibition balance in previous work [19,26]. Alpha power was defined over 8-12 Hz and computed with Welch’s method using 1-second windows and 50% overlap [19].

### 2.5. Statistical analysis

Statistical analyses were performed in MATLAB. Figure 2 summarizes the TMS-EEG and resting-state EEG outcome measures. We first examined TMS-EEG stimulation effects, then their relationship with resting-state EEG changes, and finally the direct effects of stimulation on resting-state measures.

**Figure 2.**
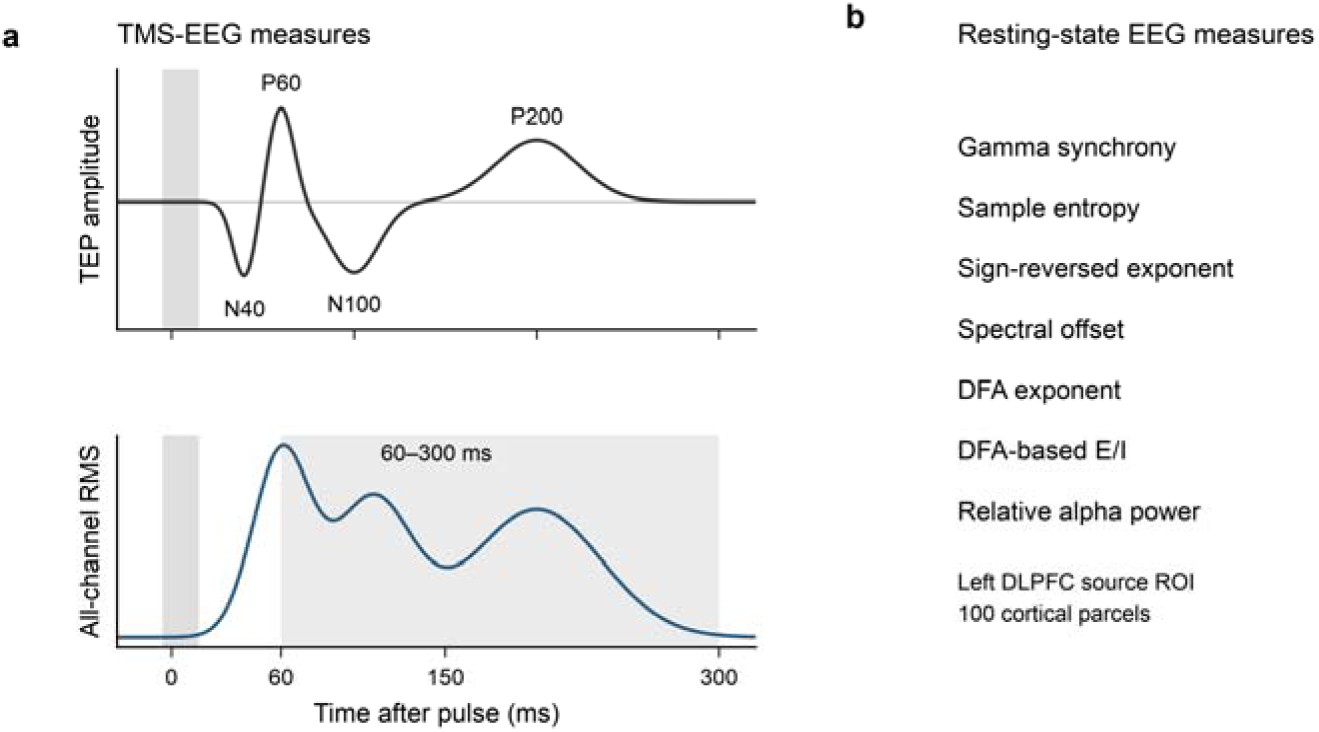
TMS-EEG and resting-state EEG outcome measures. (a) TMS-EEG response measures in scalp space: conventional TMS-evoked potential components (N40, P60, N100 and P200) in the left DLPFC channel ROI (F3, FC3, F1 and FC1), and the main endpoint, all-channel RMS over 60–300 ms. GMFP summaries, line length and the 15–300 ms window served as supporting outcomes. Curves are schematic; the grey band marks the interpolated −5 to 15 ms interval. (b) The seven source-space resting-state measures, summarized in the left DLPFC source ROI (mean of ContA_PFCl_1 L and ContA_PFCl_2 L) and across 100 Schaefer parcels. The aperiodic exponent was sign-reversed; the other measures retained their original signs.

#### Data preparation and interpretation

Each post-stimulation measurement was matched to baseline within the same participant, session, and outcome. Details of run labelling and baseline selection are given in Supplementary Methods M2. Repeated active sessions were retained separately in stimulation-effect mixed models, with participant included as a random intercept. For participant-level change correlations, repeated sessions were averaged within participant and protocol; each participant’s cTBS and iTBS values were kept together during resampling.

N40 and N100 amplitudes were multiplied by -1 so that larger values represented larger negative-going responses. Other TMS-EEG measures retained their original signs. The resting-state aperiodic exponent was also multiplied by -1, following the proposed association between flatter spectra and greater excitability [17,22].

#### TMS-EEG stimulation effects

We examined conventional TMS-evoked components and broad response-amplitude measures. We selected all-channel RMS amplitude over 60-300 ms as the main reported outcome because it summarizes response magnitude without depending on the polarity or precise latency of individual components. It also closely tracked mean GMFP and GMFP area under the curve, allowing us to present one representative measure of global response amplitude. The 60-300 ms window excluded the earliest post-pulse interval, which is particularly susceptible to residual stimulation and muscle artifacts. The remaining outcomes are reported in Supplementary Section S1.

We fitted linear mixed-effects models using restricted maximum likelihood. Post-stimulation amplitude was the outcome, with baseline amplitude, protocol, and time point as fixed effects and a random intercept for participant. The model compared each active protocol with sham, adjusting for baseline amplitude and differences between post-stimulation recording times. The main model pooled T2, T15, and T30 to estimate each active protocol’s difference from sham. Follow-up models examined each time point separately. Supplementary analyses compared the active protocols directly and tested participant-level sham changes from baseline (Supplementary Section S1).

#### Relationships between resting-state and TMS-EEG changes

Correlation analyses focused on T2 and T15 to limit the potential influence of later changes in vigilance [65]. For each resting-state measure, we averaged the source-space values from the two left DLPFC parcels (ContA_PFCl_1 L and ContA_PFCl_2 L) before calculating changes from baseline. We used this regional summary because it corresponded anatomically to the stimulation target. The correlations used one left DLPFC value per measure and recording, paired with all-channel TMS-EEG RMS. For each EEG measure, we calculated changes from the corresponding session baseline and averaged them across T2 and T15 and, where available, repeated sessions of the same protocol. This yielded one change value per participant and protocol. We then subtracted each participant’s sham change from their cTBS and iTBS changes.

For each of the seven resting-state measures, Spearman correlations assessed associations with sham-adjusted RMS changes over 60-300 ms, separately for cTBS and iTBS. We averaged the two correlations, giving each protocol equal weight, to summarize the association across protocols. The protocol-specific estimates were also examined descriptively to determine whether their directions agreed, as opposing associations could cancel when averaged.

Significance was assessed with participant-level permutation tests and 95% confidence intervals with participant-level bootstrapping, keeping each participant’s cTBS and iTBS values together (Supplementary Methods M2). Sensitivity analyses examined the influence of individual participants and sham subtraction.

#### Within-participant associations across recordings

We additionally examined whether resting-state measures tracked variation in RMS within individuals. For each of the seven resting-state measures, we fitted a separate rank-based regression with RMS as the dependent variable, the resting-state measure as the predictor, and participant-specific fixed intercepts. This analysis included baseline, T2, T15 and T30 recordings, without adjustment for protocol or recording time. Inference used a null-imposed wild cluster bootstrap-t [66] (Supplementary Methods M2). We report rank-standardized regression coefficients, uncorrected p values, and Benjamini-Hochberg q values [67].

#### Resting-state stimulation effects

We first focused on gamma synchrony because it was the only resting-state measure whose association with RMS changes survived correction in the preceding analysis. We used two complementary mixed-effects models in the left DLPFC source ROI: a baseline-adjusted model comparing each active protocol with sham at T2 and T15, and a model including baseline to estimate within-condition changes and compare these with sham changes. Both included protocol, categorical time and their interaction, with random intercepts for participant and session within participant. T30 was excluded. Participant-level wild-cluster bootstrapping provided uncorrected and maximum-statistic-adjusted p values. We then applied the same models to the remaining resting-state measures and cortical parcels; these analyses and the correction families are reported in Supplementary Section S4 and Supplementary Methods M2.

#### Multiple comparisons

We used the Benjamini–Hochberg false discovery rate procedure to account for testing multiple related hypotheses; adjusted p values are reported as q. Correction families and their sizes are described in Supplementary Methods M2.

## 3. Results

### 3.1. TMS-EEG response measures after theta burst stimulation

We first tested whether stimulation changed the overall magnitude of the TMS-evoked EEG response relative to sham. The pooled baseline-adjusted model included 354 post-stimulation observations from 24 participants. Across T2, T15, and T30, cTBS was associated with lower all-channel RMS amplitude in the 60–300 ms window (β = −0.410 µV, SE = 0.083, t = −4.95, p = 1.16 × 10⁻⁶, q = 7.65 × 10⁻⁶, 95% CI −0.572 to −0.247). Thus, the global response to a test TMS pulse was smaller after cTBS than after sham, after accounting for baseline differences. Baseline RMS strongly predicted post-stimulation RMS (β = 0.556, t = 12.14, p = 1.62 × 10⁻²⁸): recordings with larger responses before stimulation also tended to have larger responses afterward. The pooled effects were robust to removing an influential sham observation and the corresponding participant (Supplementary Section S1).

We then examined whether RMS captured changes similar to those measured by other global amplitude summaries. RMS changes correlated strongly with changes in mean GMFP and GMFP area under the curve (r = 0.993 for both), while mean GMFP and GMFP area under the curve were almost perfectly correlated (r = 1.000). These measures therefore provided largely overlapping descriptions of response-amplitude changes, supporting the presentation of RMS as a representative global measure. Supplementary analyses also showed lower all-channel RMS after both active protocols in the broader 15–300 ms window, with both effects surviving correction (Supplementary Section S1). In contrast, none of the conventional component amplitudes showed a corrected effect in the pooled models (Supplementary Section S2, Table S1 and Figure S3).

The pooled iTBS effect was also negative (β = −0.332 µV, SE = 0.081, t = −4.08, p = 5.48 × 10⁻⁵, q = 2.47 × 10⁻⁴). Like cTBS, iTBS was therefore associated with a smaller response than sham, rather than the increase expected under a facilitatory interpretation. After accounting for baseline amplitude and protocol, there was no significant overall difference between T2 and either T15 (β = −0.092 µV, p = 0.205) or T30 (β = −0.083 µV, p = 0.255). In other words, the model did not detect a common shift in response amplitude across the post-stimulation assessments.

To examine the results at each assessment, we fitted separate time-specific models. The largest estimated cTBS–sham difference occurred at T2 (β = −0.487 µV, SE = 0.151, t = −3.23, p = 0.002, q = 0.012). Estimates remained negative at T15 (β = −0.258 µV, p = 0.046, q = 0.136) and T30 (β = −0.339 µV, p = 0.040, q = 0.103), but neither survived correction. Thus, the estimated response was consistently lower after cTBS than after sham, with the clearest statistical evidence at T2 (Figure 3c).

**Figure 3.**
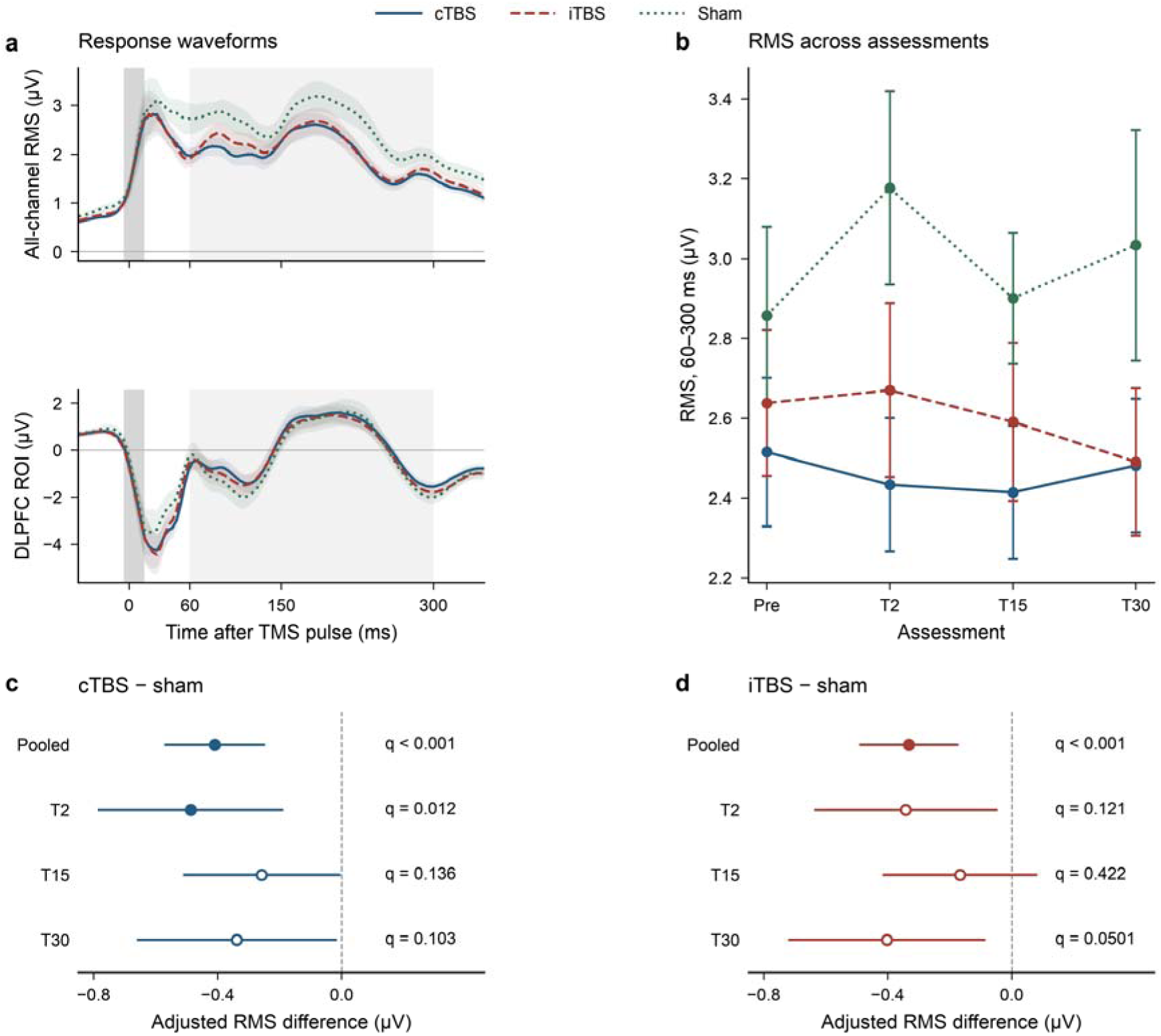
TMS-EEG responses and effects of prefrontal theta-burst stimulation. **a.** All-channel RMS and left DLPFC ROI waveforms by protocol. Pre- and post-stimulation recordings were combined within each participant and protocol to illustrate response morphology, rather than stimulation-induced changes. RMS and ROI waveforms were calculated from these participant-averaged TEPs; lines and shaded bands show group means ± SEM. Dark and light shading mark the peri-pulse interval (−5 to 15 ms) and the analysis window (60–300 ms), respectively. **b.** All-channel RMS amplitude over 60–300 ms before stimulation and at T2, T15, and T30. Points and error bars show observed means ± SEM across 24 participants, after averaging repeated sessions within participant and protocol. Pre denotes the pre-stimulation baseline. T2, T15, and T30 denote the assessments scheduled 2, 15, and 30 minutes after stimulation. **c–d.** Baseline-adjusted effects of cTBS and iTBS relative to sham, respectively, from the pooled and time-specific mixed-effects models. “Pooled” denotes a single mixed-effects model fitted to observations from all three post-stimulation assessments, with time point included as a fixed effect and one active-versus-sham coefficient estimated for each protocol. Points represent model coefficients and horizontal bars indicate 95% confidence intervals. Negative values indicate lower RMS after active stimulation than after sham. Filled points denote effects surviving Benjamini–Hochberg false discovery rate correction across 18 TMS-EEG outcomes within each contrast and model (q < 0.05); open points denote effects that did not meet this threshold. Confidence intervals are not multiplicity-adjusted. The iTBS effect at T30 was close to the corrected significance threshold (q = 0.0501). Protocol colours are consistent across panels: cTBS, blue; iTBS, red; sham, green.

The iTBS estimates were negative at all three assessments (T2: β = −0.342 µV; T15: β = −0.167 µV; T30: β = −0.403 µV). None met the corrected significance threshold, although T30 was close to that threshold (p = 0.014, q = 0.0501). These estimates followed the same direction as the pooled result, indicating lower response amplitude after iTBS than after sham. Despite differences in their time-specific significance, cTBS and iTBS did not differ significantly in direct comparisons, as reported in Supplementary Section S1.

Finally, we examined changes during sham sessions. Mean RMS increased by 0.180 µV across the pooled post-stimulation assessments (p = 0.166, q = 0.427) and by 0.320 µV at T2 (p = 0.079, q = 0.554). Neither change was statistically significant, so these checks did not establish a systematic change from baseline under sham. Because RMS showed a small, non-significant upward drift after sham but not after active stimulation (Figure 3b), the sham-controlled contrast, which compares active stimulation with sham, is the appropriate estimate of the stimulation effect. An overview of results is found in Figure 3.

#### 3.3.2. Relationship between resting-state EEG and TMS-EEG responses

We next examined whether changes in each of the seven resting-state EEG measures tracked changes in all-channel RMS over 60–300 ms, the TMS-EEG endpoint used in Section 3.1. The analysis included 24 participants. Changes from baseline were averaged across T2 and T15 and repeated sessions, then expressed relative to each participant’s sham change. For each resting-state measure, we calculated its Spearman correlation with RMS within each active protocol and averaged the two correlations to summarize the association across cTBS and iTBS. Statistical testing accounted for the same participants contributing to both protocols.

Gamma synchrony was positively associated with RMS change across protocols (mean Spearman ρ = 0.504, 95% CI 0.176 to 0.728, uncorrected p = 0.00145; Figure 4). The association remained significant after correction across the seven resting-state measures (q = 0.0101). The protocol-specific estimates were positive after both cTBS (ρ = 0.538) and iTBS (ρ = 0.470; Figure 4), showing that the positive mean did not conceal opposing relationships. Participants with more negative gamma changes tended to show more negative RMS changes, whereas those with more positive gamma changes tended to show more positive RMS changes. Thus, the two measures tracked individual differences in response relative to sham in the same direction. No other resting-state measure showed an association that survived correction for multiple comparisons (all adjusted p values > 0.05). Exploratory parcel-wise gamma–RMS maps are shown in Supplementary Section S3 and Figures S4–S5. No parcel survived correction across the 100 parcels.

**Figure 4.**
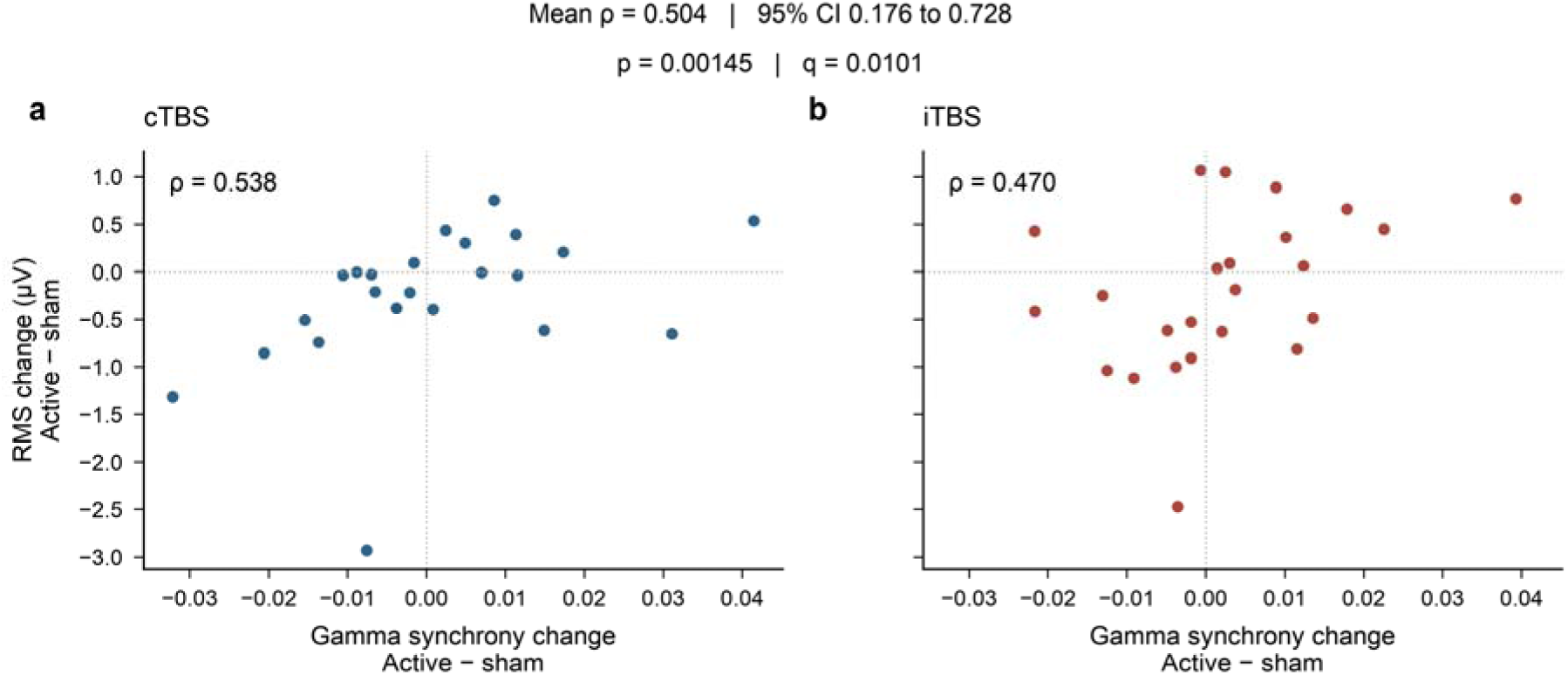
Associations between resting-state gamma synchrony and TMS-EEG RMS changes. Participant-level associations after cTBS (a, blue) and iTBS (b, red). RMS was calculated across all channels over 60–300 ms. For each measure, changes from baseline were averaged across T2 and T15 and repeated sessions, then each participant’s sham change was subtracted. Each panel shows the same 24 participants. Negative values indicate a more negative change after active stimulation than after sham; dotted lines mark zero. Panel annotations show protocol-specific Spearman correlations. The header reports their equally weighted mean, its 95% bootstrap confidence interval, the two-sided permutation p value, and the Benjamini–Hochberg FDR-adjusted q value across seven resting-state measures. Permutation and bootstrap procedures retained each participant’s cTBS and iTBS observations together.

In a participant-deletion sensitivity analysis, we omitted each participant in turn and recomputed the mean of the cTBS and iTBS Spearman correlations. The mean remained positive in all 24 analyses (range 0.455–0.571). Sensitivity analyses examining the influence of sham subtraction are reported in Supplementary Section S3 and Figure S6.

##### Within-participant associations across recordings

We next asked whether a resting-state measure being higher or lower than usual for a participant was accompanied by a corresponding difference in RMS (and vice versa). The analysis retained 472 matched recording pairs from 118 sessions in 24 participants.

Three measures showed associations at the uncorrected significance threshold: sample entropy (beta = - 0.078, 95% CI -0.150 to -0.004, p = 0.0419), the aperiodic exponent (beta = -0.094, 95% CI -0.173 to - 0.019, p = 0.0153), and DFA-based E/I (beta = -0.104, 95% CI -0.200 to -0.006, p = 0.0389). None of these associations survived correction across the seven measures (q = 0.091 for each), and no other measure showed a corrected association. Gamma synchrony was not associated with within-participant RMS variation (beta = -0.016, 95% CI -0.265 to 0.215, p = 0.887, q = 0.887). Thus, this analysis did not establish a reliable within-participant association after correction for multiple comparisons.

### 3.3. Direct effects of stimulation on resting-state measures

We first examined gamma synchrony because its association with RMS changes survived correction in the preceding analysis. In 24 participants, baseline-adjusted mixed-effects models found no significant gamma difference between either active protocol and sham in the left DLPFC ROI at T2 or T15 (all uncorrected p ≥ 0.462). A complementary model including baseline found no significant within-condition gamma changes (all p ≥ 0.331) or differences in change between active stimulation and sham (all p ≥ 0.419). No cortical gamma effect survived maximum-statistic correction. Thus, gamma tracked individual differences in RMS change without showing a detectable group-level stimulation effect.

For the other resting-state measures, no active-versus-sham contrast survived correction in either the left DLPFC source-space ROI or the parcel-wise analyses across the 100 Schaefer cortical parcels. Some within-condition changes from baseline survived correction, but these were not significantly different from sham changes and therefore did not establish stimulation-specific modulation. Full results are reported in Supplementary Section S4 and Figure S7. Parcel-wise stimulation coefficients for all seven resting-state measures are shown in Supplementary Figures S8–S14.

## 4. Discussion

This study asked whether DLPFC excitability after theta burst stimulation can be quantified with TMS-EEG and whether resting-state EEG can estimate the same physiological change. We used excitability in an operational sense, following the logic that a cortical area can be perturbed and the magnitude of its response can be measured [1]. The main result was that both cTBS and iTBS reduced the broad TMS-evoked EEG response quantified as RMS to subsequent single-pulse stimulation. This effect was clearest for all-channel RMS amplitude in the conservative 60-300 ms window, was supported by related global response-amplitude measures, and was estimated against a sham condition recorded with identical procedures, which controls for time-related drift such as the small, non-significant increase observed after sham (Figure 3b). The cTBS reduction was the most robust over time, whereas the iTBS reduction was significant only in the pooled model; the two active protocols did not differ significantly. Finally, TMS-EEG measures for both conditions showed a positive correlation selectively for the previously validated gamma synchrony index [16,18].

The first implication is methodological. Conventional TMS-evoked potential peaks are useful, and pharmacological and paired-pulse work shows that specific components can carry information about neurotransmission [28,29]. However, peak amplitudes were not the most sensitive way to capture the neuromodulatory effect in this DLPFC dataset (see Moffa et al. [40,41] and Nikolin et al. [42]). Relying on single TEP peaks, previous analyses of this dataset found no significant TBS effects [41,42]. Here, with simple global measures that do not differ from those used in the earliest TMS-EEG studies of cortical reactivity and effective connectivity [33,34,68], we observed a clear effect of TBS relative to sham. This effect was statistically robust: it survived correction across 18 outcomes, was reproduced by every global measure (GMFP, line length) and in the broader 15–300 ms window, and remained significant after removing an influential sham observation or the corresponding participant (Supplementary Section S1). The broader response-amplitude approach was better aligned with the operational definition of excitability and with recent work using evoked-response magnitude, stimulation-response curves, and pulse-evoked RMS measures to quantify cortical responsiveness [30,33,35–37]. For this reason, the present findings support the use of global response-amplitude measures as a practical perturbational readout when studying non-motor cortical targets.

The cTBS result was also physiologically coherent. cTBS is conventionally expected to reduce motor cortical excitability, and here it reduced the TMS-EEG response amplitude over DLPFC. However, theta burst stimulation effects are not deterministic. Even in M1, iTBS and cTBS effects vary substantially across individuals and depend on the recruited interneuron circuitry, baseline physiology, and protocol details [6–8]. The pooled iTBS coefficient was also negative, rather than facilitatory. We therefore do not interpret the iTBS result as evidence for canonical iTBS-induced excitation over left DLPFC. Physiologically, both cTBS and iTBS might result in initial depression of excitability due to a general overstimulation of cortical neurones, which process might be even more pronounced for cTBS [69], since many pulse bursts are applied without any break in between. Moreover, the DLPFC is embedded in distributed control networks, and prefrontal TMS-EEG responses are more exposed to state, sensory factors and compensatory dynamics [32,70,71].

The sham-controlled design, identical test pulses in all sessions, and auditory masking limit the role of non-specific factors. The white noise used for masking can itself modulate cortical excitability [72,73], but it was applied identically in all conditions. Nevertheless, because auditory and somatosensory responses contribute to TMS-evoked potentials at the latencies analysed here [31,74,75], and the sham procedure did not reproduce the scalp sensation of active TBS, a contribution of differences in sensory processing or arousal after active stimulation cannot be fully excluded. The absence of corrected changes in the individual N100 and P200 components argues against this explanation.

There was a positive relationship between TMS-EEG and the gamma synchrony metrics, but none of the resting-state measures provided robust standalone evidence for active neuromodulation after accounting for sham and state drift. The association between gamma synchrony and TMS-evoked responses was specific to gamma among multiple candidate measures, present after both cTBS and iTBS, robust to leave-one-out checks, and consistent with the relationship we previously reported for M1 excitability [18]. This result suggests that the resting state EEG measure is a proxy for TMS-EEG excitability, but the exact relationship remains to be elucidated. We find this measure selective because it has been initially validated against direct cortical stimulation, while other measures were validated e.g. looking into vigilance and pharmaco-states or cognitive functioning. Here, we still relied on the relationship between TMS-induces changes and resting state EEG data, while gamma synchrony alone did not differentiate between different protocols on its own. This might be due to stronger variability and general noise levels in these measure that make it less sensitive compared to stimulation-based measures. Our analysis is a first step towards replacing TMS-based excitability measures with more economical resting state measures in the future. Larger studies should develop a formula to translate the one into the other.

Overall, our results add to the ongoing debate that observations made in M1 should not be transferred to other cortical areas without critical examination [10,11]. Cortical areas such as the DLPFC and other association cortices are embedded in large scale networks with fluctuating within- and between network states and have furthermore different cytoarchitectonic properties [76]. A combination of methods, such as EEG, fMRI and behavioral testing can help in the future to better characterize responses to TMS of different cortical areas.

This study has limitations. First, it is a reanalysis of a public dataset of 24 participants with a single sham session per participant [40], so sham-based estimates were less precise than active estimates. Second, the sham procedure did not reproduce the somatosensory features of active TBS, and targeting was scalp-based (F3). Third, resting-state measures were estimated in source space from 64-channel EEG, which limits spatial resolution [54]. Finally, post-stimulation assessments ended at 30 minutes, so longer-lasting effects could not be evaluated.

## 5. Conclusion

In this sham-controlled DLPFC dataset, global TMS-evoked response amplitude detected a reduction relative to sham after both cTBS and iTBS that conventional components and earlier peak-based analyses of the same data did not capture. This clear, sham-controlled effect, similar for both protocols, does not support transferring the inhibitory–excitatory distinction from M1 to the DLPFC. Resting gamma synchrony remained informative because it tracked TMS-EEG response changes across subjects for cTBS and iTBS. Future DLPFC studies can use TMS-EEG response amplitude as the perturbational anchor and test resting-state EEG measures against it on a larger scale to identify exact translation between the two measures.

## Data availability

The dataset analyzed in this study is publicly available on Figshare+ (doi:10.25452/figshare.plus.c.5910329) [43] and is described in Moffa et al. [40].

## CRediT authorship contribution statement

Anna-Lisa Schuler: Conceptualization, Writing – original draft, Writing – review & editing. Gian Marco Duma: Formal analysis, Writing – review & editing. Ravjot Rehsi: Data curation, Writing – review & editing. Gurwinder Johal: Data curation, Writing – review & editing. Giovanni Pellegrino: Conceptualization, Formal analysis, Writing – original draft, Writing – review & editing.

## Declaration of generative AI and AI-assisted technologies in the writing process

During the preparation of this work the authors used Claude (Anthropic) to check references and to edit the manuscript. After using this tool, the authors reviewed and edited the content as needed and take full responsibility for the content of the published article.

## Acknowledgements

We thank Adriano H. Moffa, Stevan Nikolin and colleagues for making their dataset openly available.

