## supplementary file for "Theta burst stimulation of the left dorsolateral prefrontal cortex reduces cortical reactivity irrespective of protocol"

### Supplementary Methods

#### M1. Dataset and preprocessing details

In the source study, each participant was scheduled to complete five sessions in a single-blinded, sham-controlled crossover design. Sessions were separated by at least one week. The first three sessions included one iTBS session, one cTBS session, and one sham session in pseudo-randomized order. The final two sessions included one additional iTBS session and one additional cTBS session, also in pseudo-randomized order. Each participant could therefore contribute two iTBS sessions, two cTBS sessions, and one sham session, which explains the smaller number of sham sessions in the analysis.

For TMS-EEG, source .mat files were imported into EEGLAB as continuous datasets. Channel locations were assigned using the standard BESA 10-5 montage distributed with EEGLAB/DIPFIT. TMS events were extracted from the Marker channel. GEDAI was run in EEGLAB as EEG = GEDAI(EEG, ‘auto+’, 12, 0.5, ‘precomputed’, 1, 0, Inf, ‘eeg’). After extended infomax ICA, ICLabel components were removed when the probability of muscle, eye or heart activity was ≥ 0.80, of line noise ≥ 0.90, and of channel noise ≥ 0.70. For resting-state EEG, input files were continuous eyes-open recordings, and channel locations were assigned with the same BESA 10-5 montage.

#### M2. Data preparation, statistical inference and correction details

Resting-state post-stimulation runs 1–3 were labeled T2, T15, and T30 to match the preceding TMS-EEG blocks. The resting-state baseline was taken from pre-rest run 2 whenever available; otherwise, the available pre-rest runs were averaged.

For the participant-level associations between resting-state and RMS changes, significance of the mean correlation was assessed using 100,000 participant-level permutations, shuffling RMS values relative to resting-state values while keeping each participant’s cTBS and iTBS values together. Two-sided p values were reported alongside 95% confidence intervals obtained from 20,000 participant-level bootstrap samples, retaining both protocols and both measures together. The same resampling procedures were applied to all seven measures.

For the within-participant analysis, all matched baseline, T2, T15, and T30 recordings from cTBS, iTBS, and sham sessions were retained, with baseline entered once per session. Both variables were ranked across recordings and standardized to unit variance before fitting. The participant-specific intercepts separated within-person associations from stable differences between participants. Inference used a null-imposed wild cluster bootstrap-t with 99,999 Rademacher draws at the participant level; pointwise 95% confidence intervals were obtained by test inversion. These coefficients are slopes on the pooled-rank scale, not Spearman correlation coefficients. Time and protocol were not covariates; within-participant variation therefore includes differences between visits as well as within visits. For the direct resting-state effects, the baseline-adjusted model used post-stimulation values at T2/T15 as the outcome, session baseline as a covariate, protocol, categorical time and their interaction, and participant and nested-session random intercepts (236 observations). The complementary model included Pre/T2/T15 as outcomes, with protocol-by-assessment effects and the same random intercepts (354 observations); baseline was entered once per session, not also as a covariate. Both used REML, with sham and T2 or Pre as reference levels, respectively. Inference used 9,999 synchronized participant-level Rademacher draws in an unrestricted wild-cluster bootstrap-t. Marginal residuals were resampled, GLS coefficients were refitted with the estimated covariance held fixed, and CR1 participant-cluster standard errors were recomputed. Two-sided tests used centered bootstrap statistics and plus-one p values; pointwise intervals used the bootstrap absolute-t critical value. This is approximate inference, not an exact permutation test or a full REML refit in each draw. Benjamini–Hochberg correction was applied across the 18 TMS-EEG outcomes for each active-versus-sham contrast, separately to the sham-only checks, and across the seven resting-state measures in each association analysis; the resting-state models used maximum-statistic correction across the 14 ROI contrasts and the 1,400 parcel contrasts of each measure (jointly across the six measures in Section S4: 84 ROI and 8,400 cortical tests); association confidence intervals and sensitivity-analysis p values were not multiplicity-adjusted.

### S1. TMS-EEG screening and endpoint selection

The TMS-EEG screen included conventional N40, P60, N100 and P200 amplitudes (Section S2), GMFP summaries (mean, peak and area under the curve), RMS and line length, each in the 60–300 ms main window and the 15–300 ms sensitivity window. Change scores for GMFP area under the curve and mean GMFP were almost identical (r = 1.000) and nearly interchangeable with all-channel RMS (r = 0.993 for each); GMFP peak was less redundant (r = 0.866 with RMS). We therefore report all-channel RMS over 60–300 ms as the main endpoint and treat the other measures as correlated sensitivity outcomes. Supplementary Figures S1 and S2 show the grand-average responses and GMFP traces.

All global measures reproduced the RMS result in the pooled model. Over 60–300 ms, cTBS reduced GMFP area under the curve (β = −91.8, q = 7.65 × 10⁻⁶), mean GMFP (β = −0.383, q = 7.65 × 10⁻⁶), GMFP peak (β = −0.798, q = 2.61 × 10⁻⁶) and line length (β = −0.0117, q = 7.65 × 10⁻⁶) relative to sham, and iTBS reduced the same measures (GMFP area under the curve β = −75.6, mean GMFP β = −0.315, GMFP peak β = −0.609, all q = 2.47 × 10⁻⁴; line length β = −0.00864, q = 9.88 × 10⁻⁴). In the 15–300 ms window, cTBS reduced GMFP area under the curve, mean GMFP, RMS (β = −0.355 µV) and line length (all q ≤ 1.44 × 10⁻⁴), with parallel but smaller iTBS effects (all q ≤ 0.00139). Time-specific RMS estimates are shown in main Figure 3.

The sham-only tests did not detect a change in the main endpoint: all-channel RMS (60–300 ms) showed no pre–post difference at T2 (mean change = 0.320 µV, p = 0.0785, q = 0.554), T15 (0.044 µV, p = 0.780, q = 0.878) or T30 (0.177 µV, p = 0.375, q = 0.730), or when averaged across them (0.180 µV, p = 0.166, q = 0.427). No sham test of any TMS-EEG outcome survived correction (all q ≥ 0.258). In direct comparisons of the active protocols, iTBS minus cTBS RMS was 0.098 µV (p = 0.071, q = 0.313). The estimate favoured lower RMS after cTBS, with substantial uncertainty in the direct comparison.

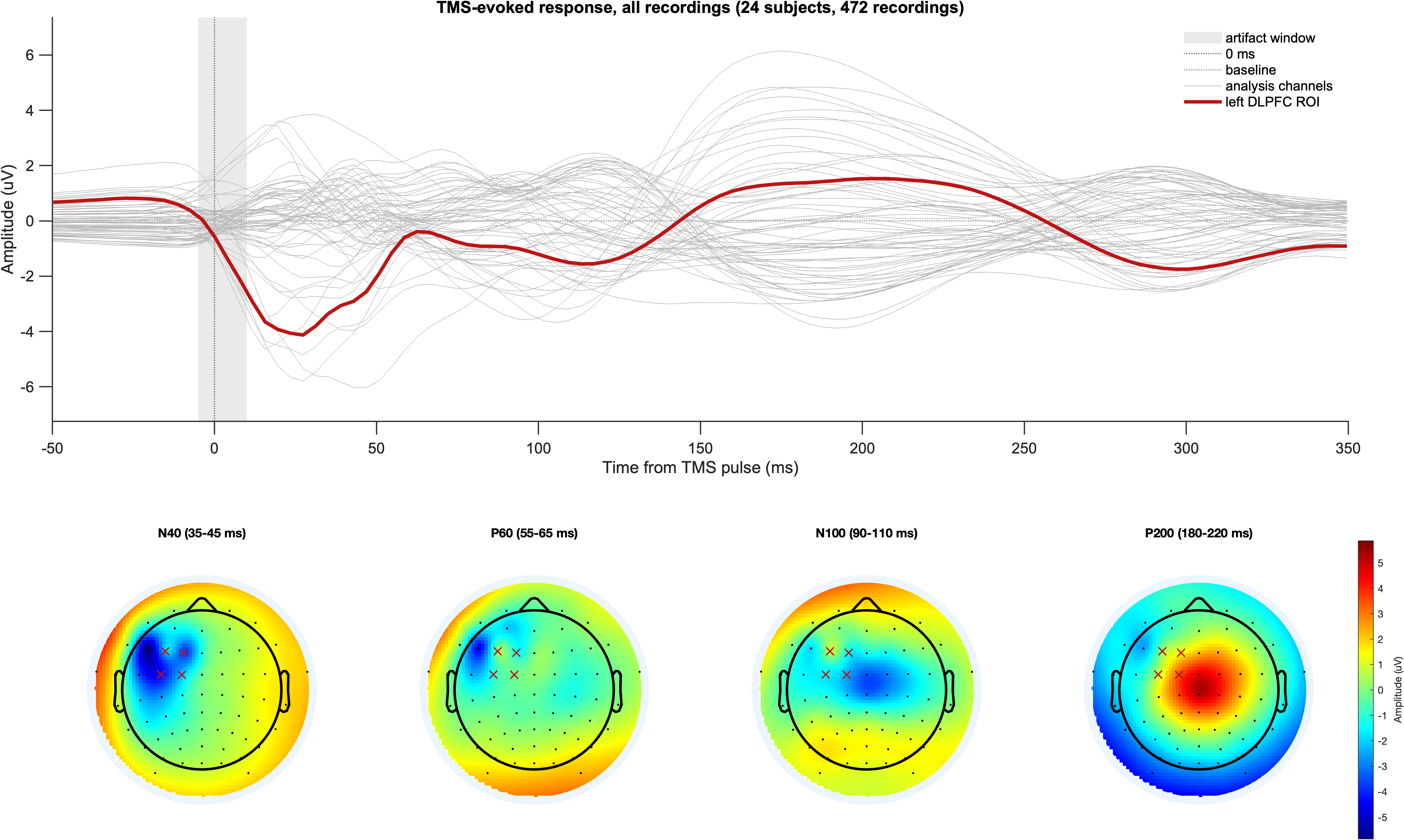

**Supplementary Figure S1.** Grand-average TMS-evoked responses across all 472 recordings from 24 participants, combining protocols and assessments. Grey traces show analysis channels and the red trace shows the left DLPFC scalp-channel ROI. Scalp maps show the component windows labelled above each map; red crosses mark ROI channels.

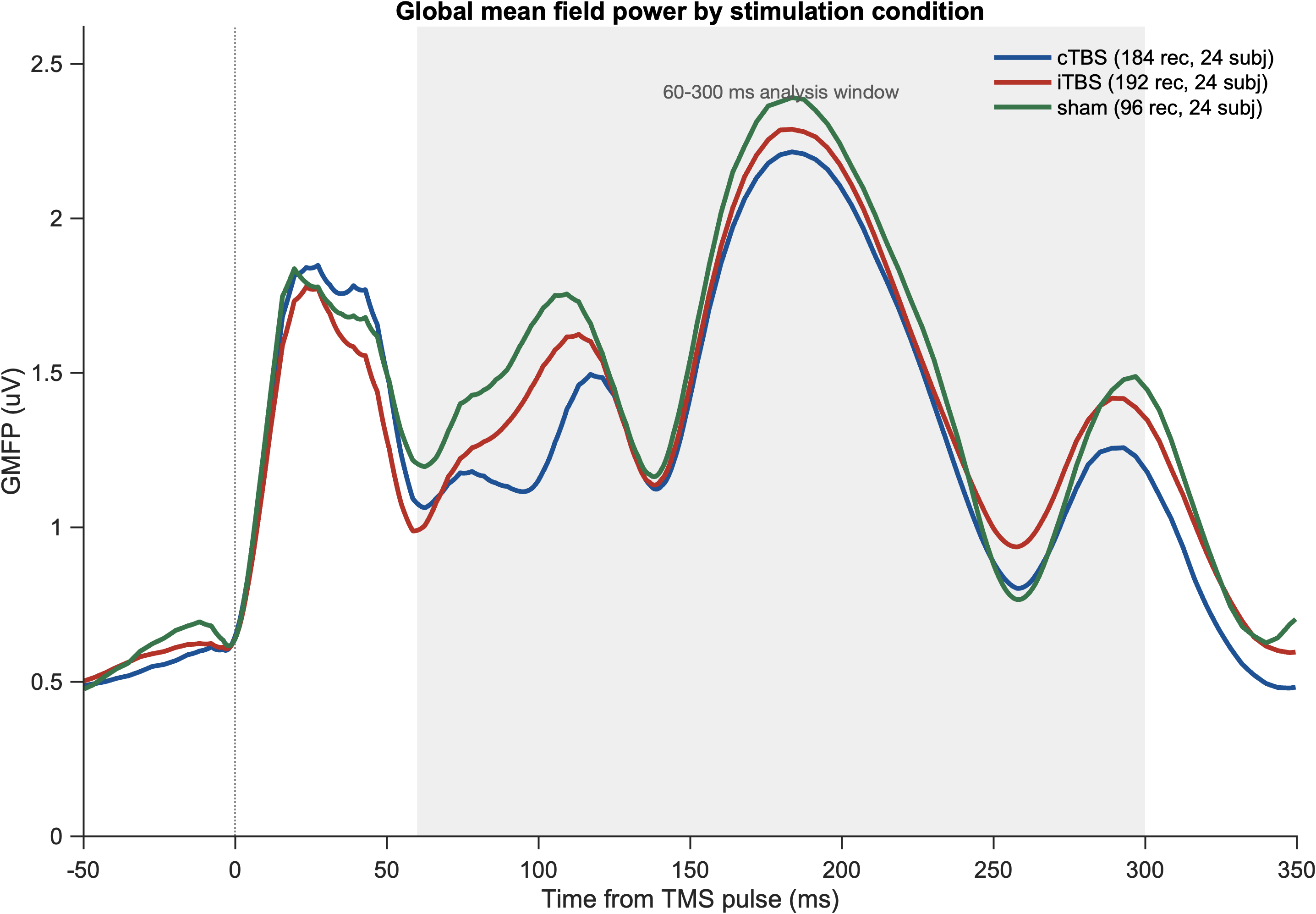

**Supplementary Figure S2.** Grand-average GMFP by stimulation protocol, combining pre- and post-stimulation recordings (184 cTBS, 192 iTBS and 96 sham recordings; 24 participants per protocol). The shaded area marks 60–300 ms. These descriptive traces do not separate time points or estimate stimulation-induced changes.

### S2. Conventional TMS-evoked potential components

**Methods.** N40, P60, N100 and P200 amplitudes were measured in the left DLPFC scalp-channel ROI (F3, FC3, F1 and FC1) in windows of 35–45, 55–65, 90–110 and 180–220 ms; N40 and N100 were sign-reversed so that larger values indicate larger negative-going responses. Models and correction were as for RMS (main Section 2.5).

**Results.** Each pooled model included 354 post-stimulation observations from 24 participants. No component differed significantly between either active protocol and sham (all uncorrected p ≥ 0.063; all q ≥ 0.081; Table S1 and Supplementary Figure S3). All pooled 95% confidence intervals included zero. No time-specific comparison survived correction; the smallest q was for N40 after iTBS at T30 (β = 1.457 µV, p = 0.0300, q = 0.0676). Thus, unlike the global measures, the conventional components gave no corrected evidence of a stimulation effect, although this does not establish equivalence between conditions.

**Supplementary Table S1.** Pooled baseline-adjusted component effects relative to sham.

| **Component** | **Protocol** | **β (µV) [95% CI]** | **p** | **q** |
| --- | --- | --- | --- | --- |
| N40 | cTBS | 0.622 [-0.152, 1.397] | 0.115 | 0.129 |
| N40 | iTBS | 0.701 [-0.066, 1.468] | 0.073 | 0.105 |
| P60 | cTBS | -0.524 [-1.075, 0.028] | 0.063 | 0.081 |
| P60 | iTBS | -0.391 [-0.938, 0.156] | 0.161 | 0.181 |
| N100 | cTBS | -0.010 [-0.488, 0.468] | 0.967 | 0.967 |
| N100 | iTBS | 0.081 [-0.388, 0.551] | 0.734 | 0.734 |
| P200 | cTBS | 0.067 [-0.305, 0.439] | 0.723 | 0.766 |
| P200 | iTBS | 0.123 [-0.247, 0.492] | 0.514 | 0.544 |

CI, confidence interval; β, active-minus-sham coefficient.

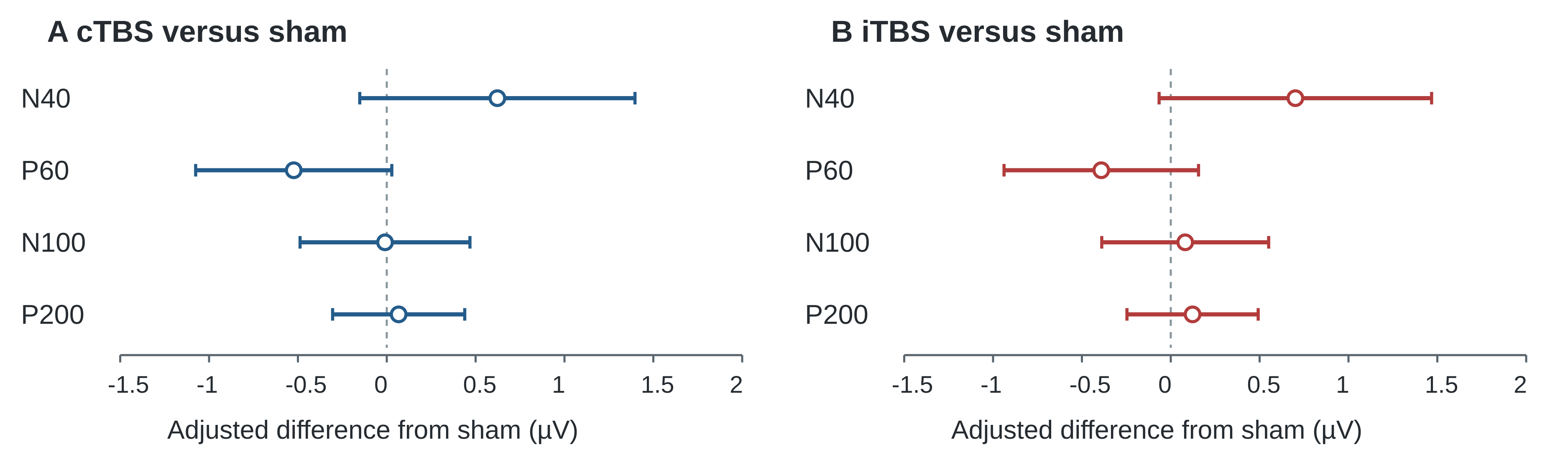

**Supplementary Figure S3.** Pooled active-versus-sham differences in conventional TMS-evoked component amplitudes. Points show baseline-adjusted coefficients for cTBS (A, blue) and iTBS (B, red); bars show unadjusted 95% confidence intervals. The dotted line marks zero. Open points denote q ≥ 0.05. N40/N100 estimates use sign-reversed amplitudes; positive estimates therefore indicate larger negative-going responses. No pooled component effect survived FDR correction.

### S3. Parcel-wise gamma–RMS associations and sham sensitivity

We repeated the participant-level analysis from main Section 3.2 across the 100 Schaefer cortical parcels. Parcel-level gamma changes and all-channel RMS changes were averaged across T2 and T15 and repeated sessions, then sham-adjusted within participant. We calculated Spearman’s ρ separately for cTBS and iTBS and took their equally weighted mean. Two-sided permutation tests used 100,000 participant-level permutations, retaining the paired protocol observations.

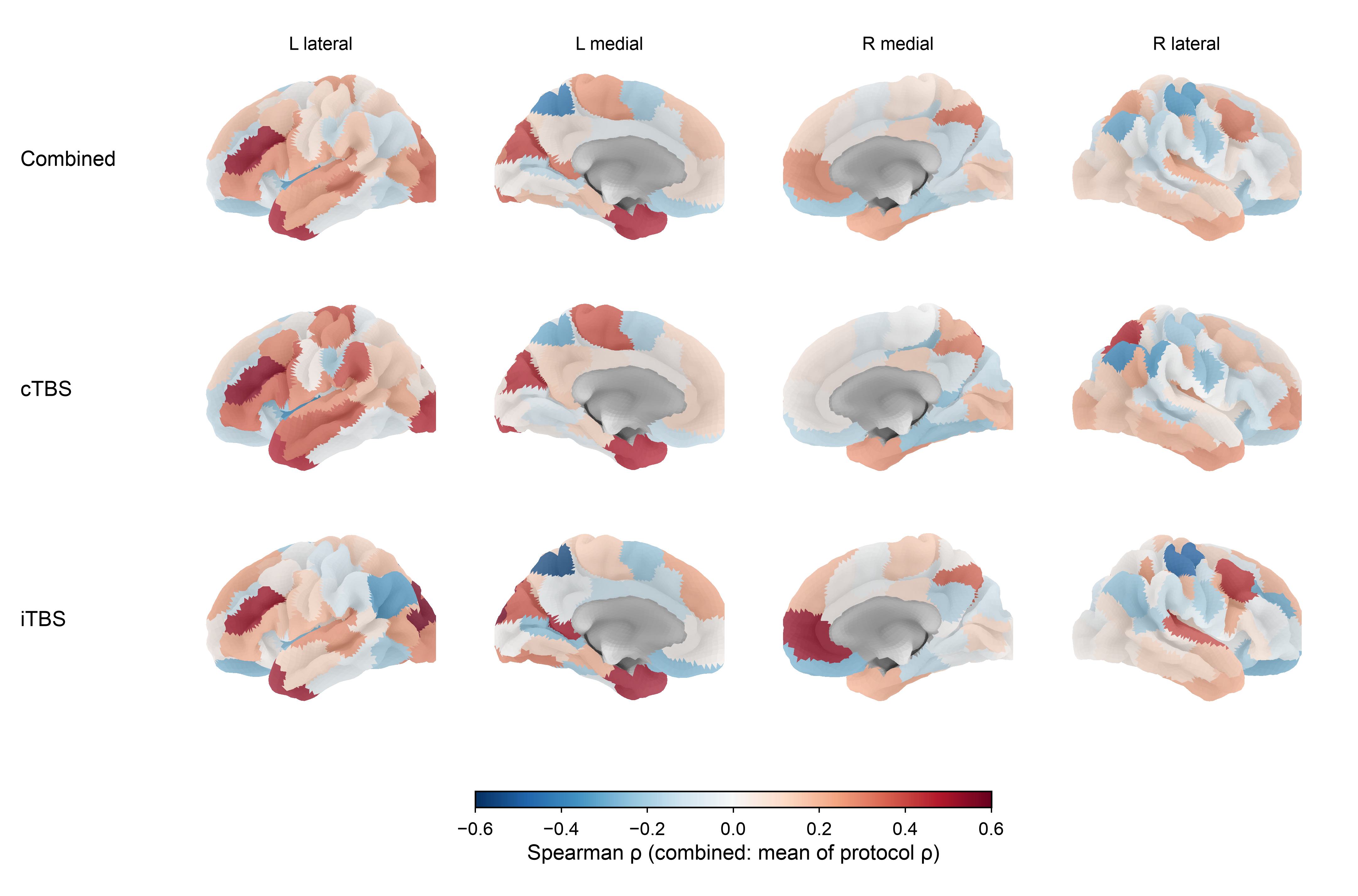

Supplementary Figure S4. Parcel-wise gamma–RMS associations. Colour shows Spearman’s ρ for each protocol and their equally weighted mean for the combined map.

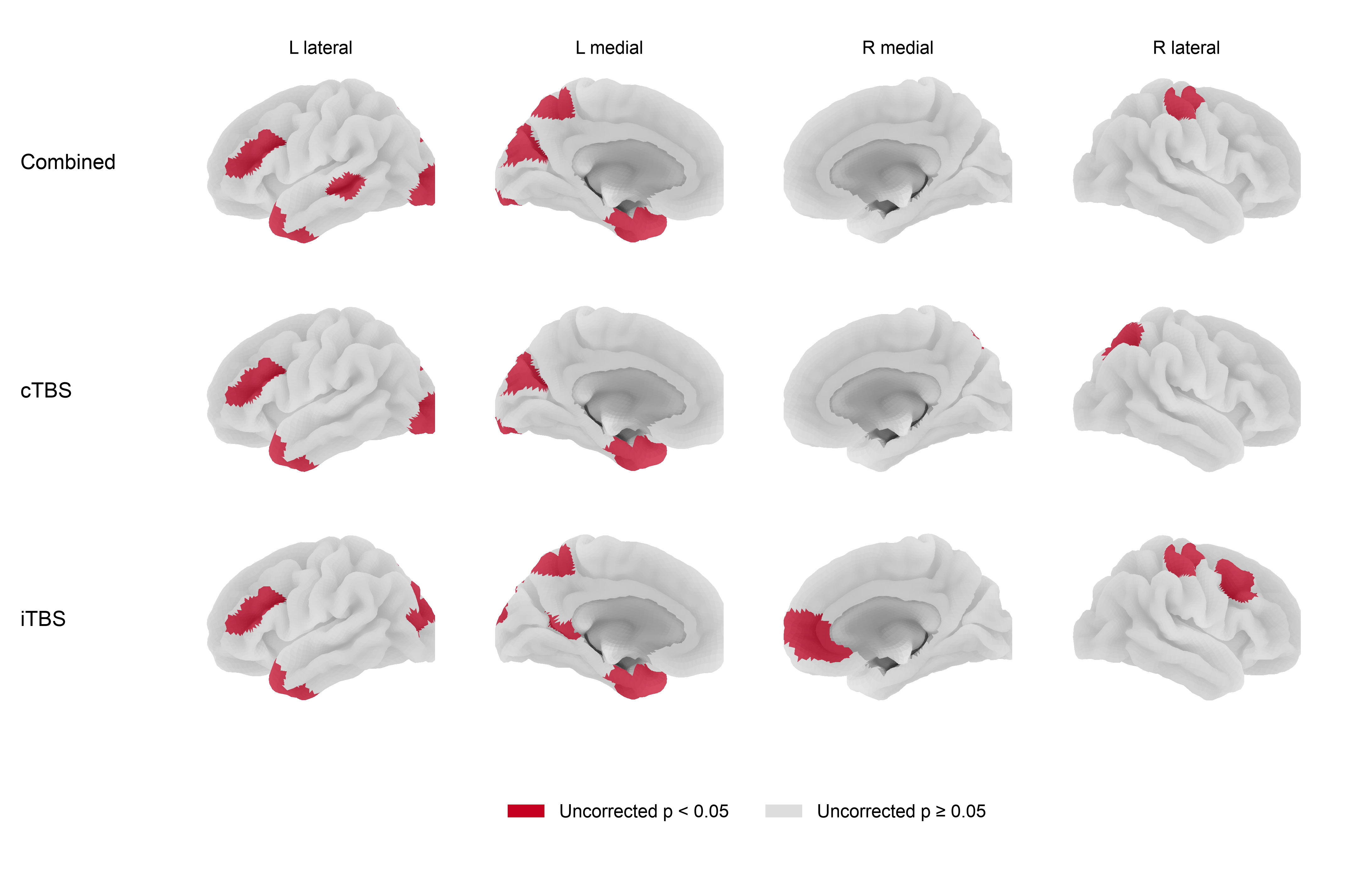

Supplementary Figure S5. Exploratory parcel-wise gamma–RMS associations. Red indicates a nominal two-sided permutation p < 0.05 without correction for multiple comparisons. All other parcels are shown in neutral grey.

Furthermore, To test whether the gamma–RMS association depended on subtracting each participant’s sham change, we repeated the analysis in Section 3.2 of the main text using raw post-minus-baseline changes (averaged across T2 and T15 and repeated sessions) without sham subtraction. The combined association was weaker (mean Spearman ρ = 0.218, 95% CI −0.065 to 0.469, uncorrected p = 0.136), with protocol-specific estimates of ρ = 0.383 after cTBS and ρ = 0.053 after iTBS. Sham subtraction removes, within each participant, changes that also occur after sham, such as effects of time and vigilance; because the same sham visit enters both measures, part of the sham-adjusted association could also reflect correlated changes during that visit.

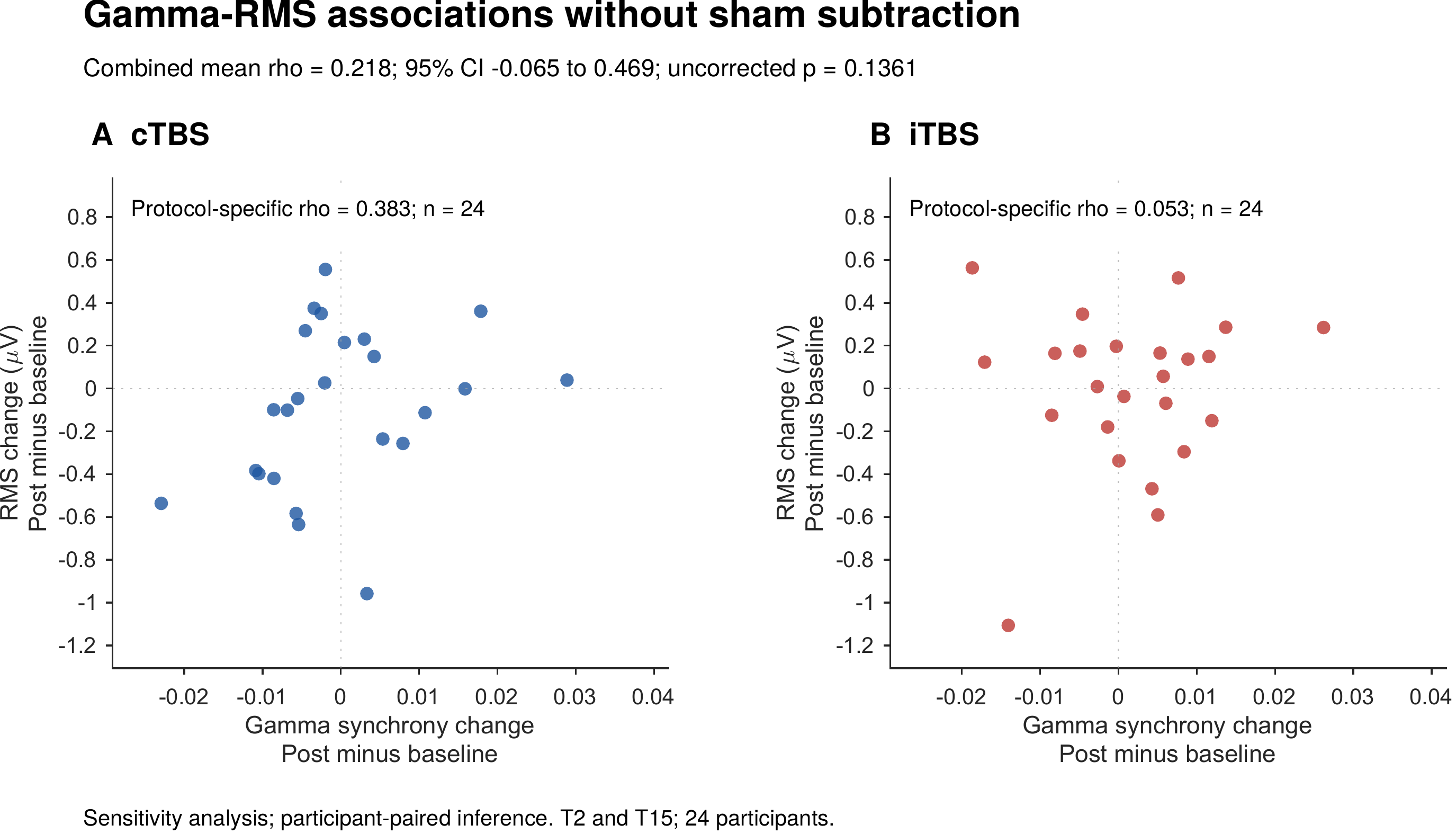

**Supplementary Figure S6.** Gamma–RMS associations without sham subtraction. Participant-level associations between changes in resting-state gamma synchrony and TMS-EEG RMS (post minus baseline; T2 and T15) after cTBS (A, blue) and iTBS (B, red), without subtraction of the sham change. Each panel shows the same 24 participants; dotted lines mark zero. Panel annotations give protocol-specific Spearman correlations; the header gives their equally weighted mean, its 95% bootstrap confidence interval and the uncorrected two-sided permutation p value. Resampling retained each participant’s cTBS and iTBS observations together.

### S4. Stimulation effects on the remaining resting-state measures

Supplementary Figure S7 shows the observed time courses of the six resting-state measures other than gamma synchrony in the left DLPFC ROI. All measures were analyzed with the two complementary mixed-effects models described in main Section 2.5. No active-versus-sham contrast survived correction in the ROI or cortex. Within the ROI, iTBS T15 changes in entropy, sign-reversed exponent and offset survived 14-test, measure-specific correction (adjusted p = 0.0148, 0.0231 and 0.0089). Only offset remained significant after joint correction across 84 ROI tests (β = −0.1154, pointwise 95% CI −0.1785 to −0.0524; uncorrected p = 0.0012, adjusted p = 0.0362). Across cortex, 11 within-condition contrasts survived the joint 8,400-test correction (one exponent and ten offset contrasts); none was an active-versus-sham effect. Full ROI and cortical contrast tables, with both correction scopes, are available with the analysis code (see Data availability in the main text).

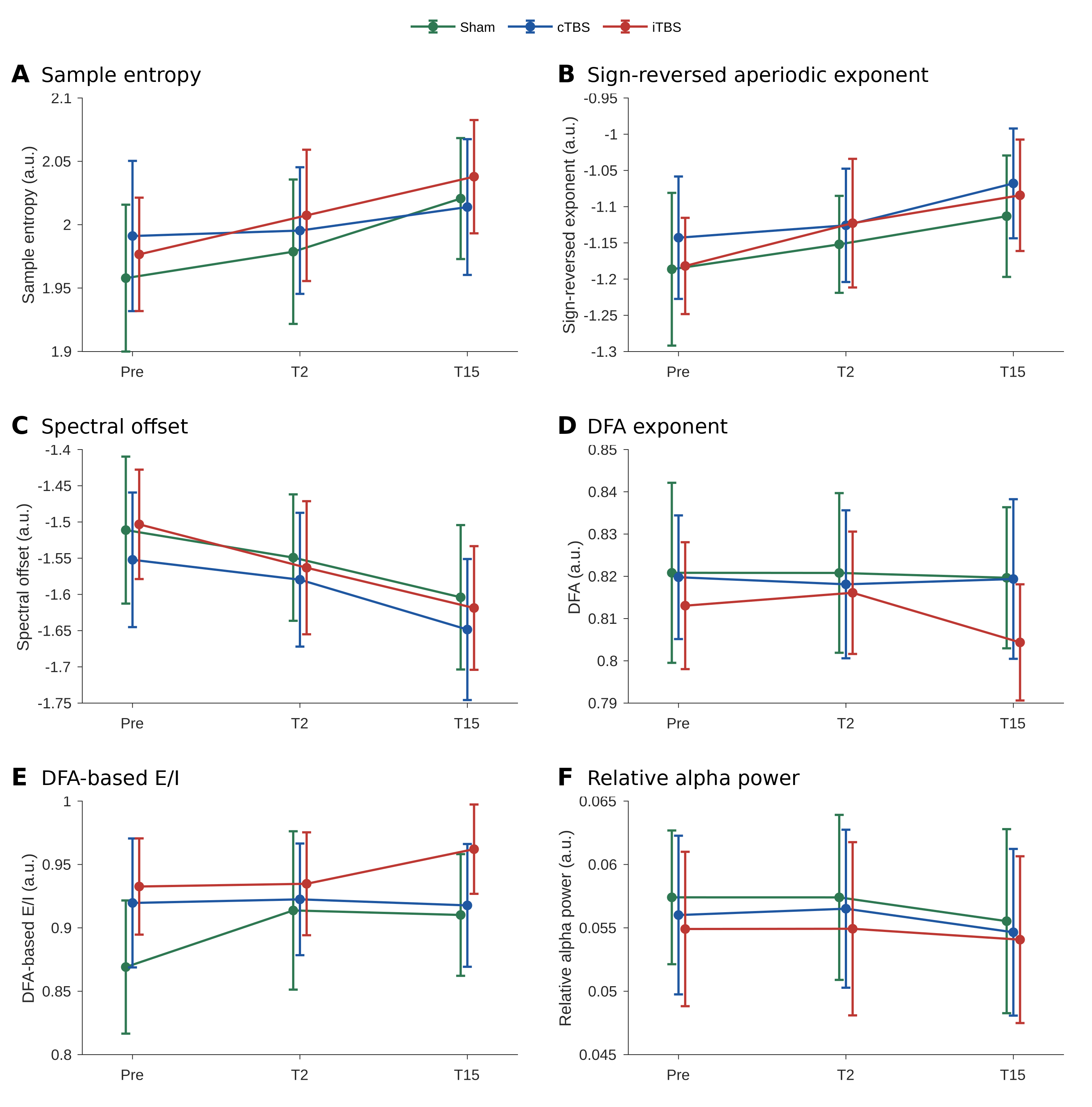

**Supplementary Figure S7.** Remaining resting-state measures in the left DLPFC ROI before and after stimulation: (A) sample entropy, (B) sign-reversed aperiodic exponent, (C) spectral offset, (D) DFA exponent, (E) DFA-based E/I and (F) relative alpha power. Observed values at Pre, T2 and T15 for sham (green), cTBS (blue) and iTBS (red); repeated sessions were averaged within participant and protocol for display; points show means across 24 participants and bars show 95% confidence intervals. Sessions were retained separately in all models. No active-versus-sham comparison survived maximum-statistic correction. Model estimates (baseline-adjusted differences, differences in change and within-condition changes) for all measures, contrasts and parcels are available with the analysis code.

Cortical maps of resting-state stimulation effects

Figures S8–S14 show baseline-adjusted active-minus-sham coefficients in each Schaefer parcel at T2 and T15. Each measure has its own colour scale in the original response units. No active-versus-sham parcel contrast survived maximum-statistic correction under either model formulation.

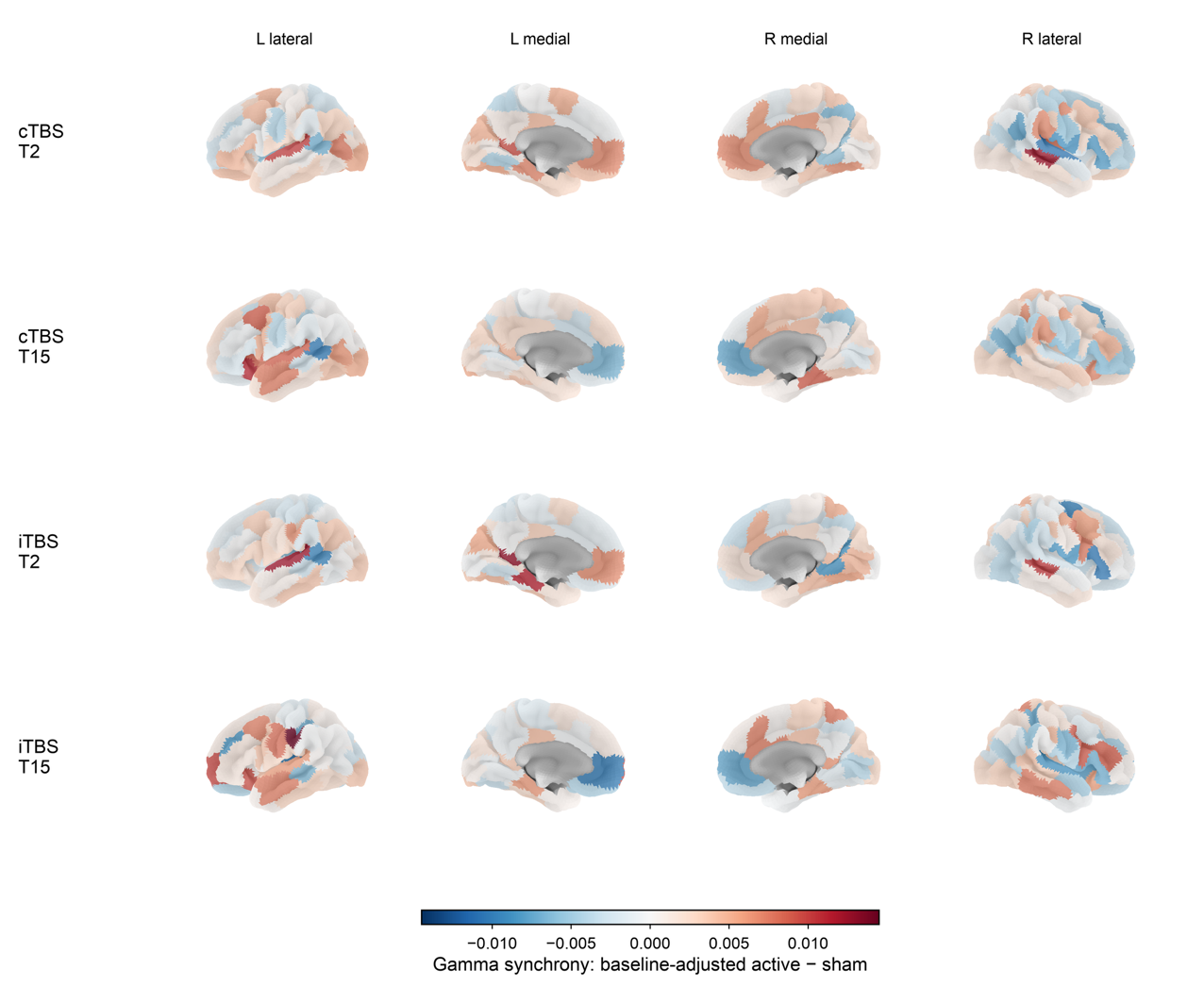

Supplementary Figure S8. Gamma synchrony. Colour indicates the baseline-adjusted active-minus-sham coefficient by parcel.

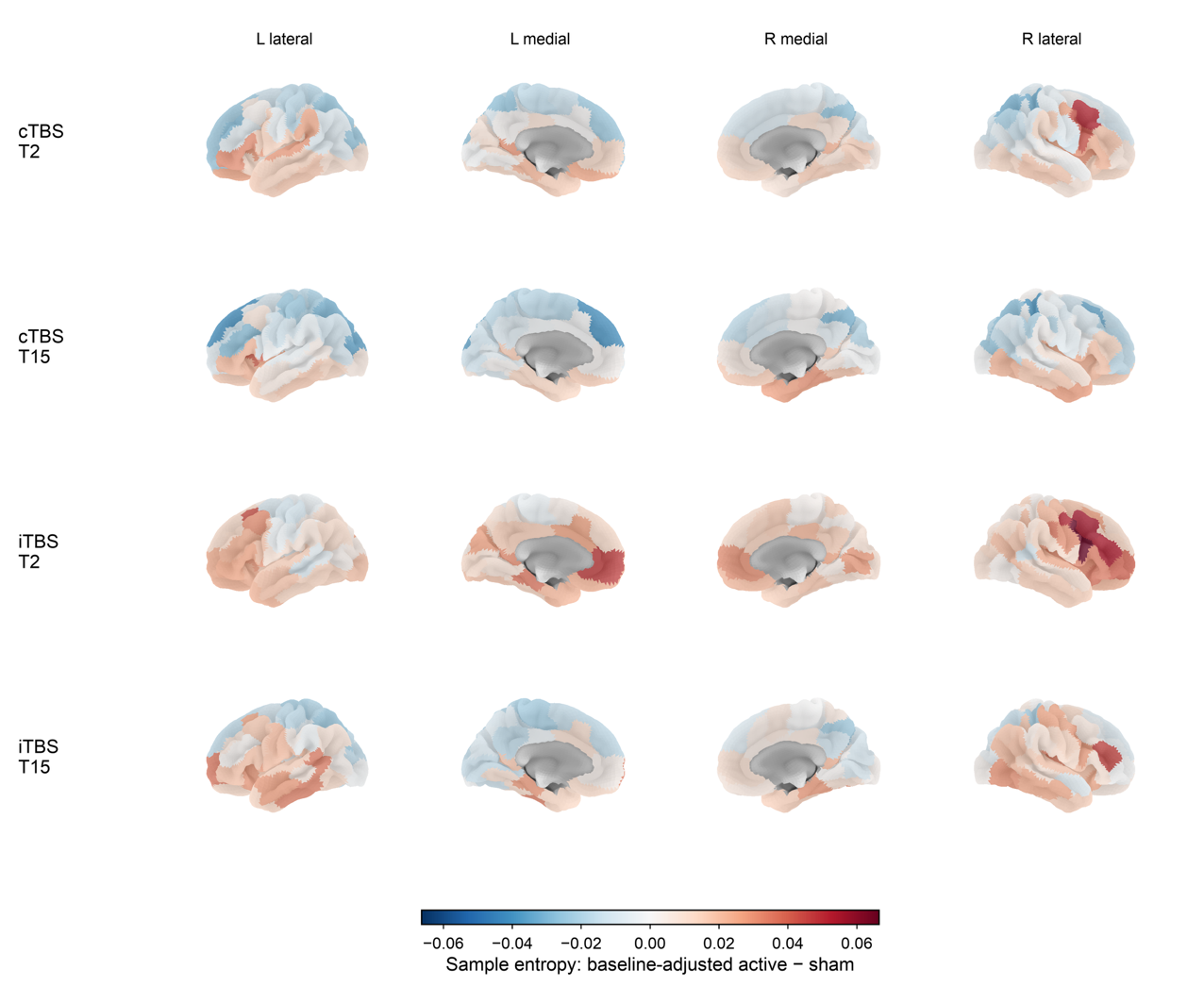

Supplementary Figure S9. Sample entropy. Colour indicates the baseline-adjusted active-minus-sham coefficient by parcel.

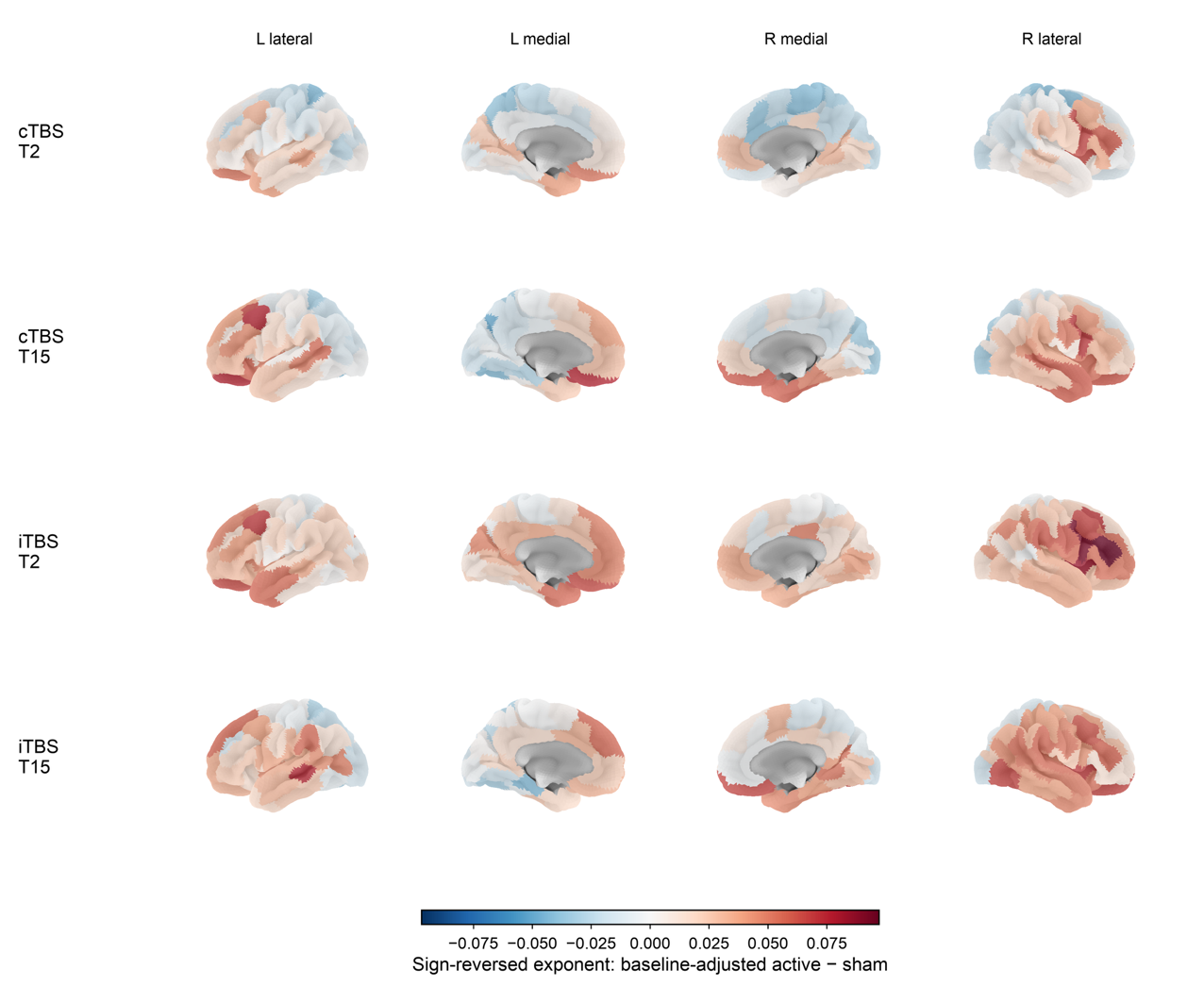

Supplementary Figure S10. Sign-reversed aperiodic exponent. Colour indicates the baseline-adjusted active-minus-sham coefficient by parcel.

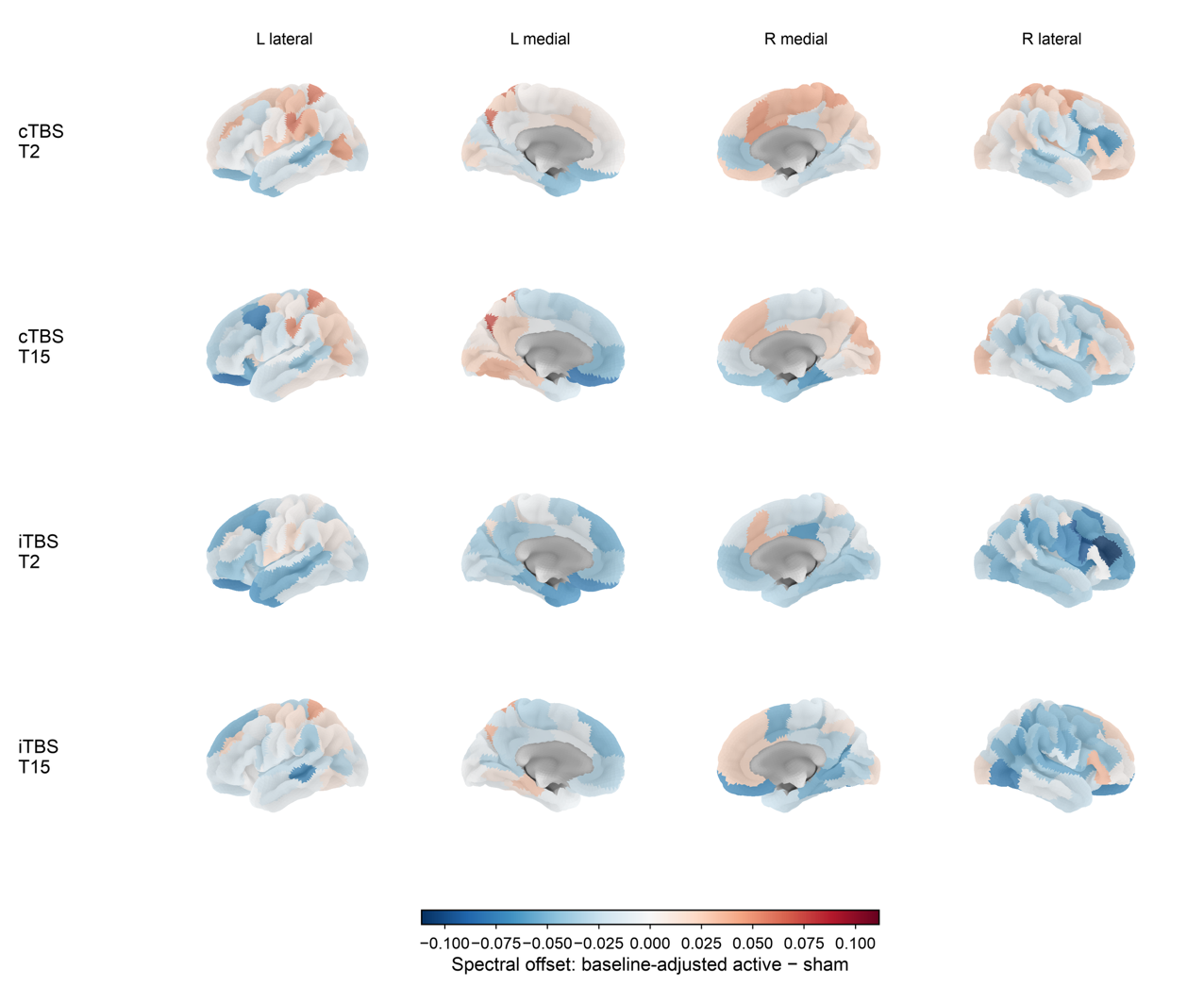

Supplementary Figure S11. Spectral offset. Colour indicates the baseline-adjusted active-minus-sham coefficient by parcel.

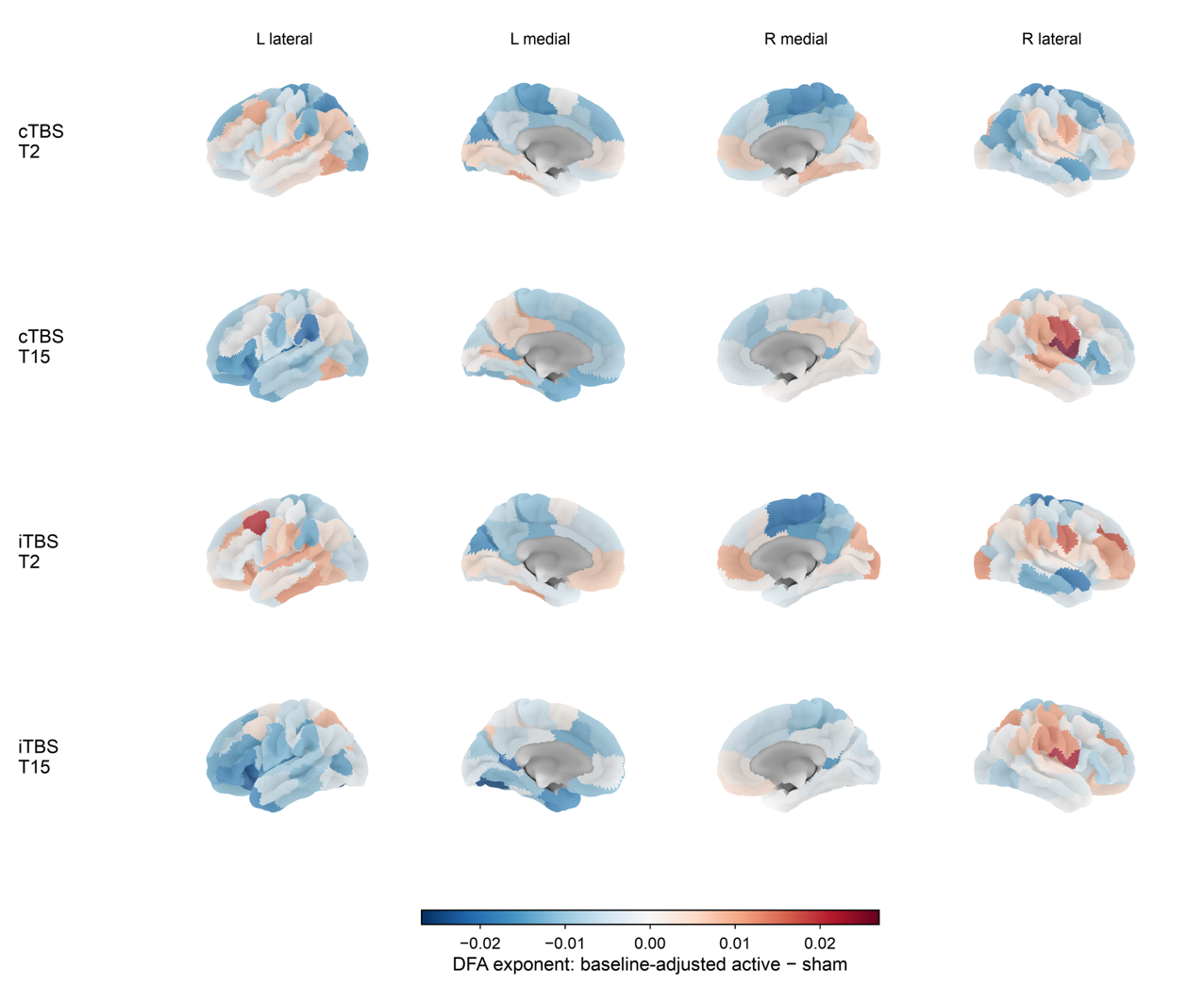

Supplementary Figure S12. DFA exponent. Colour indicates the baseline-adjusted active-minus-sham coefficient by parcel.

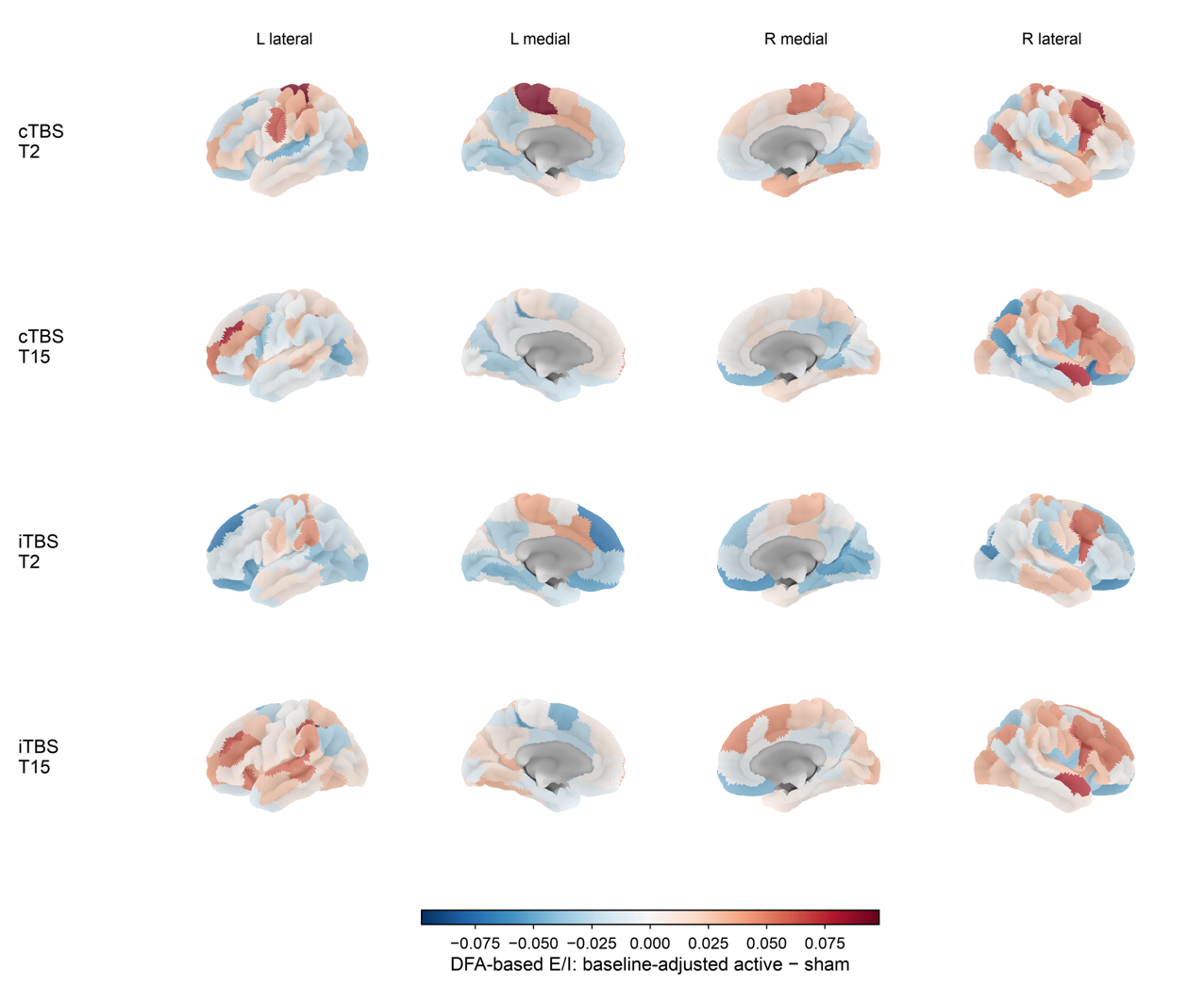

Supplementary Figure S13. DFA-based E/I. Colour indicates the baseline-adjusted active-minus-sham coefficient by parcel.

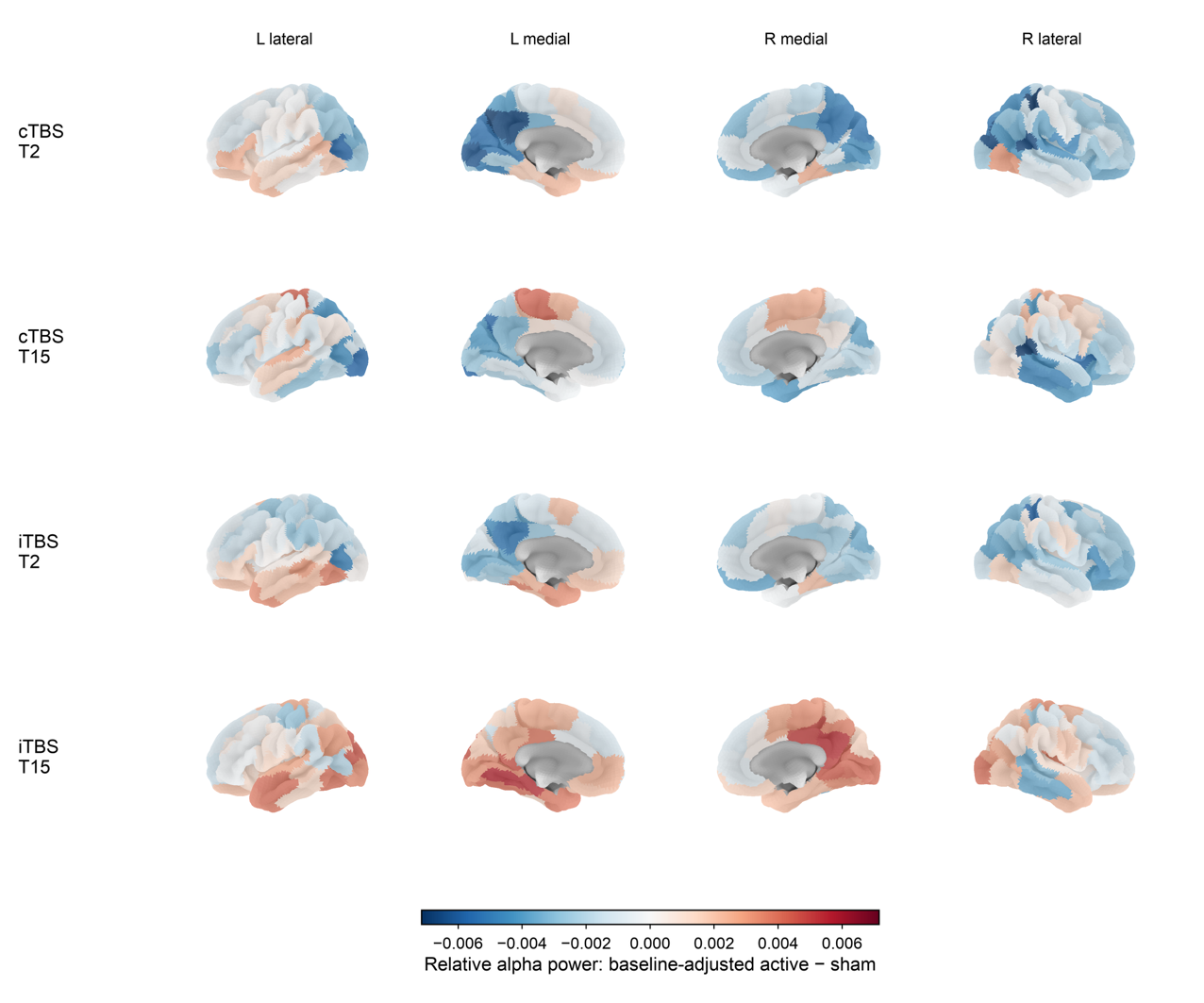

Supplementary Figure S14. Relative alpha power. Colour indicates the baseline-adjusted active-minus-sham coefficient by parcel.
